# CreatiPhage-Prot: Towards modular phage genome design with a fill-in-the-middle protein language model

**DOI:** 10.64898/2026.11.29.769981

**Authors:** Hao Ding, Nannan Wu, Tianyi Qiu

## Abstract

Many phage design questions start with a genome of interest and a single protein to change. We developed CreatiPhage-Prot (CP-Prot), a 107.4-million-parameter protein language model that fills gaps in ordered records of phage coding sequences, so that one locus can be rewritten while its neighbors stay fixed. Across 16 held-out loci from eight PHROG families, supplying the target family and category increased requested-family top hits from 2 to 313 of 400 draws and the number of confident ESMFold predictions (≤1,000 residues, pLDDT≥70) from 40 to 320. Generated sequences shared a median 40.7% global identity with their closest detected training hit, with one exact copy in 400 draws. At a chosen locus, family-adapted CP-Prot generated substantially diverged proteins up to∼800 residues long whose predicted structures aligned nearly end-to-end with natural references. Rewriting the tail nozzle locus of phage PS3-1 (PHROG 457) with cluster-balanced adaptation lowered median identity to the closest adaptation-set homolog from 88.1% to 53.0% across 72 draws, and representative monomers spanning 33.5–63.9% identity superimposed onto the 790-residue T7 cryo-EM subunit (7BOY) across 763–785 residues (min-TM 0.882–0.923). Folded as six-chain complexes with template-free AlphaFold 3, seven designs at 51.1–63.9% identity matched the 4,740-residue 7BOY *C*_6_ ring at TM-scores of 0.973–0.986 (1.87–2.64 Å C*α* RMSD) and recovered 56.3–73.0% of experimental inter-chain contacts. For the cyanophage bilin lyase CpeT, adaptation raised matches to the 1.8-Å crystal structure 5HI8 from 0 to 71 of 72 draws (median identity 49.7%). Rebuilt (3*Z*)-phycoerythrobilin holoproteins aligned with 5HI8 across 130–133 of its 134 residues (1.16–1.86 Å C*α* RMSD), and 11 of 37 confident designs, down to 44.1% identity, remained within natural P-HM1 chromophore-stability bounds across 50 ns explicit-solvent trajectories from three starting poses.

## 1 Introduction

Genome language models have made a phage genome a tractable unit of generation. Trained on phage DNA, megaDNA generated sequences up to 96 kb containing recognizable phage proteins [1]. Evo extended nucleotide modeling across prokaryotic and phage genomes, and Evo 2 extended it across domains of life [2, 3]. Merchant et al. used Evo to generate functionally related genes from genomic DNA prompts [4]. Using Evo 1 and Evo 2 with *ϕ*X174 as a template, King and colleagues obtained 16 experimentally viable phages [5]. These models write a genome as a whole. Much phage engineering instead starts from a genome that already works and changes one component, whether the property of interest is the nozzle of a short tail or pigment binding by a metabolic protein [6, 7]. That framing poses a narrower question: which protein could occupy a chosen locus while the surrounding genes stay fixed?

Protein language models supply the residue-level resolution this question requires. ProGen learned to generate proteins from functional tags and yielded experimentally active lysozymes [8], and ProGen2 scaled autoregressive modeling across large protein collections [9]. ProtFIM conditions a missing segment on both ends of the same chain, PoET conditions on homologous sequences, and gLM uses neighboring protein embeddings to predict gene function and co-regulation [10–12]. Dejean et al. used cross-protein context to predict masked residues in viral genomes [13]. At the DNA level, CPDD uses both flanks for sequence restoration in phage genomes [14]. None of these treats a whole coding gene as the unit to be written back into its own genomic neighborhood: the flanks of ProtFIM lie within a single chain, PoET conditions on a homologous family, and gLM reads neighboring proteins for annotation. CreatiPhage-Prot (CP-Prot) takes the missing unit to be a complete protein and its flanks to be the proteins encoded on either side of it in the same record.

We evaluate the model in three stages. We first ask whether it places a protein of a requested family at a withheld locus, and how the resulting sequences compare with simply retrieving a training protein that carries the same label. We then ask what the surrounding record predicts, at the resolution of a gene and of a residue. Finally we adapt the model to two families with high-resolution experimental references, an∼800-residue T7-like hexameric tail nozzle and the phycoerythrobilin-binding *β*-barrel CpeT, and examine whether substantially diverged proteins written into a chosen locus still fold into structures that align nearly end-to-end with natural references, assemble into *C*_6_ rings with native-like interfaces, and retain bound chromophores in explicit-solvent dynamics.

## 2 Results

### 2.1 A protein infilling model for phage coding records

CP-Prot reads translated genes in genomic order and observes both flanks when predicting a withheld protein (Fig. 1a–c). Its source catalogue contains 33.09 million distinct proteins from 571,595 public parent sequences, with 559,361 parent records (7.52 billion tokens) in the training partition. Every gene carries its family, functional category, strand, length bin and intergenic spacing; at the withheld locus, the two functional fields (family and functional category) can either be supplied or left unspecified while locus geometry (strand, length bin and spacing) remains fixed. That switch defines the two arms used throughout the general panel: both arms see the same flanks and reuse the same sampling seeds, so any difference between them is attributable to the target functional fields alone (Fig. 1b). We first measure family recovery across eight PHROG families at 16 held-out loci.

**Figure 1:**
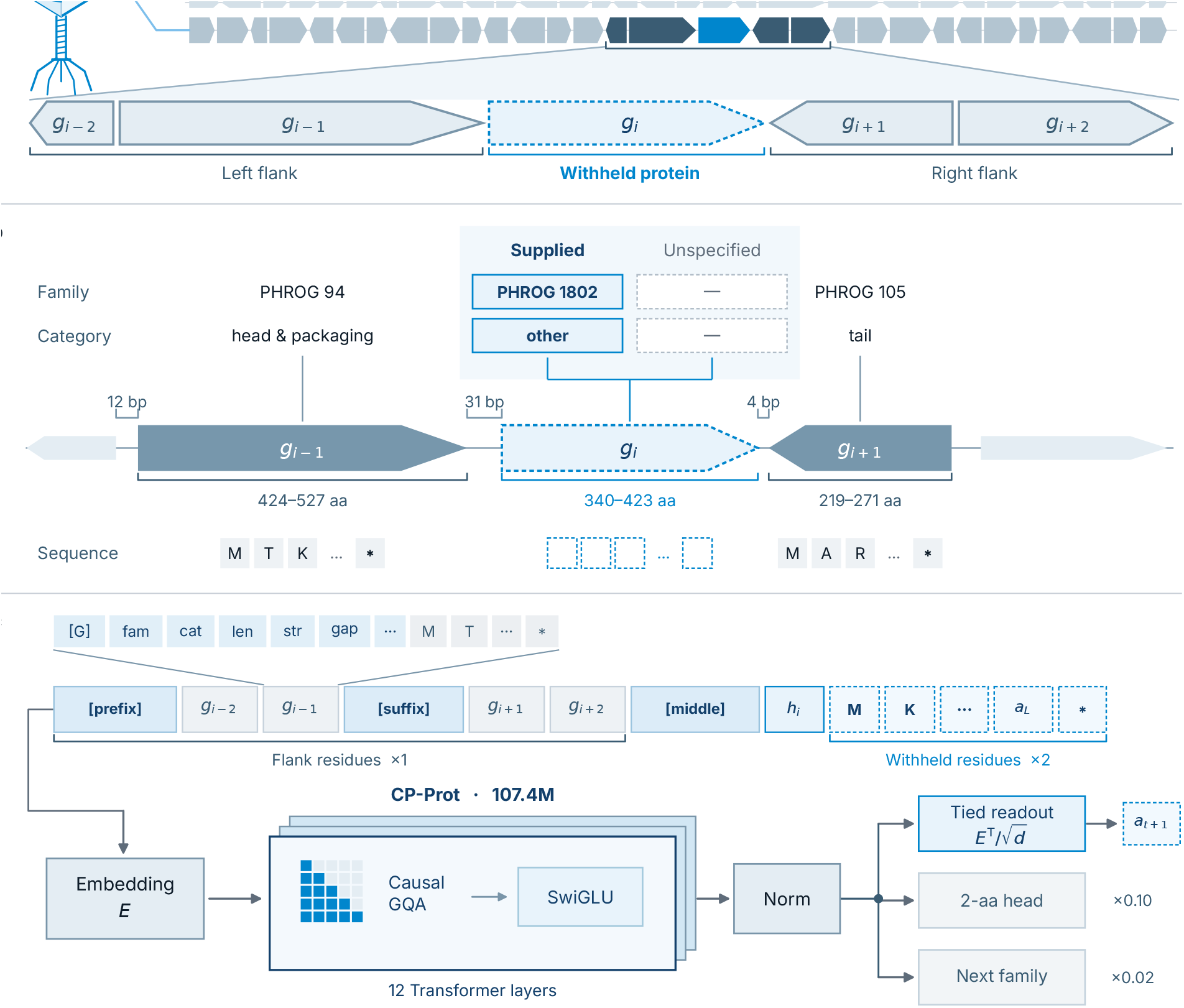
Inferring a missing protein in its genomic context. (a) One parent record is selected from the catalogue and five genes around a withheld protein are enlarged. (b) Per-gene metadata and amino acid sequence at the withheld locus (*g_i_*) and its immediate neighbors (*g_i−_*_1_*, g_i_*_+1_). Arrows show coding strand, brackets below the genes show length bins, and paired ticks mark the preceding gaps. The two arms share locus geometry, flanking sequences and sampling seeds. One supplies the target family and category and the other leaves them unspecified. (c) Fill-in-the-middle sequence arrangement, single-gene token structure (gene-start marker `[G]`, condition header and residues), 12-layer CP-Prot backbone with causal grouped-query attention and SwiGLU, and loss weights on flank residues (×1), withheld residues (×2, after target header *h_i_*) and auxiliary 2-mer (×0.10) and next-family (×0.02) heads.

### 2.2 Family identity can be specified at a missing locus

Across 16 fixed loci (two per family, 25 draws per locus), target functional metadata yielded 376 PHROG hits in 400 draws, ranking the requested family first in 313 (78.25%) and matching its functional category in 370 (92.50%), compared with 2 requested-family top hits (0.50%), 23 same-category hits (5.75%) and 62 PHROG hits when those two fields were left unspecified (Supplementary Table S3). Same-label retrieval recovered 305 of 400 requested families overall (76.25%; 370 same-category hits); paired per-locus differences (CP-Prot minus retrieval, out of 25 draws) spanned -6 to +10 (median -0.5, IQR -2.5 to +3.5; higher at seven loci, tied at one and lower at eight, with the +8 net difference driven by PHROG 1 integrases at +9, +10 and PHROG 1802 radical SAM proteins at +4, +4; Fig. 2a). Whereas every retrieval draw copies a training protein verbatim, CP-Prot draws averaged a median 40.7% global identity to their closest training hit across the 352 draws returning an MMseqs2 match (221 below 50%, one exact copy, and 48 without a detectable hit; Fig. 2d). Thus all 313 correct-family CP-Prot draws were non-identical to training (297 at *<*100% identity to a detected hit and 16 without a hit, versus 0 of 400 for retrieval). Under weak Pareto dominance over binary family accuracy and training distance across the 352 pairs with a detected hit, CP-Prot dominated in 327 pairs, comprising 297 correct-family draws at *<*100% identity (244 with both arms correct and 53 with CP-Prot only) and 30 pairs in which neither arm matched the top-1 family (*<*100% versus 100% identity), compared with one pair favoring retrieval (the single exact copy, which missed the requested family) and 24 trade-offs (Supplementary Table S5).

**Figure 2:**
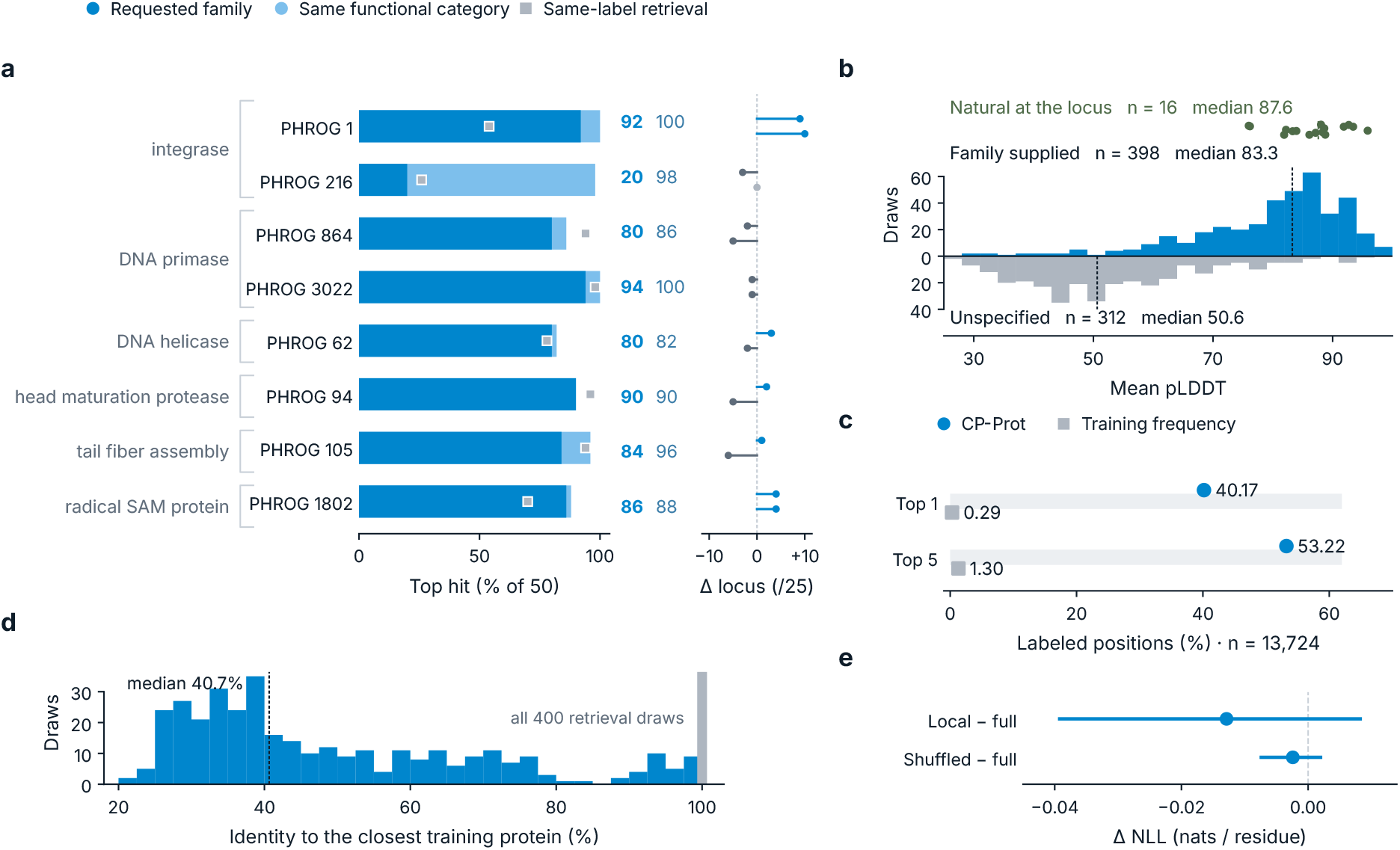
Family recovery and context at gene and residue resolution. (a) Left: 50 conditioned draws across two held-out loci per family; dark bars show requested-family top hits, light bars same-category hits, grey squares same-label retrieval, and numbers give family and category percentages (queries without a hit stay in the denominator). Right (Δ locus): paired per-locus differences in requested-family hits (CP-Prot minus retrieval, out of 25 draws) across all 16 loci. (b) ESMFold mean pLDDT over draws within the 1,000-residue limit (*n* = 398 conditioned, 2 excluded; *n* = 312 unspecified, 88 excluded; 320/400 versus 40/400 meet both≤1,000 aa and pLDDT ≥70). Green points mark the 16 withheld natural proteins. (c) Next-family accuracy across 13,724 labeled positions in 512 held-out records versus training-frequency ranking (macro-average over 3,166 families: 32.83%). (d) Global identity to the closest training protein across the 352 CP-Prot draws with an MMseqs2 hit (48 had no hit; all 400 retrieval draws sit at 100%). Across all 400 draws, 313/400 CP-Prot outputs match the requested family without copying training (versus 0/400 for retrieval); among the 352 hit-bearing pairs, 327 satisfy weak Pareto dominance (297 correct-family draws plus 30 neither-correct pairs), with one retrieval win and 24 trade-offs. (e) Mean paired ΔNLL across 64 natural targets in 32 same-family pairs (95% bootstrap intervals).

Seven families yielded 40–47 correct top hits per 50 draws, whereas PHROG 216 yielded ten, with 39 of 50 assigned to PHROG 1 (both annotated as integrases; Fig. 2a). Same-label retrieval showed the same overlap (13 of 50 for PHROG 216 and 27 of 50 for PHROG 1), confirming sequence-search overlap between the two integrase families and accounting for the rise from 313 family hits to 370 category hits.

Conditioning also improved termination within ESMFold’s 1,000-residue folding limit and folding confidence: 2 of 400 conditioned draws exceeded 1,000 residues (*n* = 398 eligible) versus 88 of 400 unspecified draws (*n* = 312 eligible). Within those eligible subsets, median mean pLDDT rose from 50.64 (40 of 312 ≥70) to 83.26 (320 of 398 ≥70); over the full 400-draw denominators, 320 of 400 conditioned draws (80.0%) versus 40 of 400 unspecified draws (10.0%) met both ≤1,000 residues and pLDDT ≥70, approaching the 16 withheld natural proteins (median 87.61, 16 of 16 ≤1,000 aa and ≥70; Fig. 2b and Supplementary Table S4).

### 2.3 Context predicts gene families more clearly than individual residues

With the target family hidden at each scored gene boundary, CP-Prot ranked the observed family first at 40.17% of 13,724 positions and within its first five predictions at 53.22%. Training-frequency baselines reached 0.29% and 1.30%, respectively (Fig. 2c). Top-one accuracy averaged equally over the 3,166 families was 32.83%.

Across 64 held-out natural targets grouped into 32 same-family pairs with the target sequence and family fixed, the mean difference in residue negative log-likelihood between immediate single-gene flanks and the full parent record (local minus full) was -0.0129 nats per residue (95% pair-bootstrap interval −0.0392 to 0.0082). Shuffling gene order within the full flanks changed the mean by -0.0024 nats per residue (shuffled minus full, −0.0074 to 0.0020). With the target family supplied, neither comparison resolved a consistent residue-level gain (Fig. 2e).

### 2.4 Two family adaptations across contrasting sequence regimes

To test whether CP-Prot can generate structurally accurate proteins that diverge substantially in sequence from natural exemplars, we adapted the pretrained checkpoint to two phage families with distinct data regimes and structural requirements (Table 1). The T7-like tail nozzle family (PHROG 457) is large and locally redundant (6,079 loci, 5,858 distinct proteins, nearly all already present in the pretraining corpus): at the masked target locus, the unadapted model already folds well (median 7BOY min-TM 0.864) but concentrates on heavily sequenced clades from pretraining (39 clusters at 80% identity; median nearest-protein identity 88.1%). Whereas unweighted adaptation further collapses onto exact copies of the local target clade, grouping the adaptation set into 3,354 clusters at 95% global identity and sampling at most one locus per cluster in each epoch counteracts this clade bias and shifts generation into a diverse, low-identity regime (69 clusters at 80% identity; median 53.0% identity to the adaptation set and 24.1% to the withheld native nozzle) without losing the multi-domain fold. Conversely, the cyanophage bilin lyase CpeT is a small, sequence-diverse family (168 loci, 155 proteins) in which the unadapted model fails to fold altogether (0 of 72 crystal matches; median pLDDT 30.8), and adaptation across all 168 loci recovers the 1.8-Å *β*-barrel across the entire draw set (71 of 72 matches) at a median adaptation-set identity of 49.7%. Throughout both cases, sequence identity is measured by global Needleman–Wunsch alignment over full chain lengths rather than local search hits.

**Table 1:** Summary of the two specialist family adaptations. Arrows give paired 72-draw outcomes from pretrained CP-Prot to the family-adapted checkpoint at identical masked loci and sampling seeds. Identity is global Needleman–Wunsch identity to the nearest protein in the corresponding adaptation set (or to the experimental reference chain where noted). A CpeT crystal match requires both length-normalized TM-scores against 5HI8 chain A to reach 0.5; *F*_nat_ is the fraction of native 5-Å inter-chain heavy-atom contacts in 7BOY recovered in AlphaFold 3 hexamers.

|  | Tail nozzle (PHROG 457) | CpeT bilin lyase (PHROG 488) |
|---|---|---|
| Adaptation collection | 6,079 loci, 5,858 proteins | 168 loci, 155 proteins |
| Epoch sampling rule | ≤ 1 locus per 95% cluster (3,354 clusters) | all 168 loci per epoch |
| Evaluation design | 72 paired draws at masked PS3-1_39 | 72 paired draws across 6 loci |
| Experimental structure | 7BOY gp12 hexamer, 3.8 Å (790 aa/chain) | 5HI8 chain A, 1.8 Å (134 aa) |
| Fold hits, CP-Prot → adapted | 7BOY min-TM ≥ 0.80: 55 → 50 of 72 | 5HI8 min-TM ≥ 0.50: 0 → 71 of 72 |
| Median reference min-TM | 0.874 to 7BOY (0.850 to native PS3-1_39) | 0.716 to 5HI8 A (0.813 to native) |
| Median ESMFold pLDDT | 85.0 → 79.9 | 30.8 → 71.8 |
| Median adaptation-set identity | 88.1% → 53.0% (−27.9 pp paired) | 49.7% after adaptation |
| Exact adaptation-set copies | 0 of 72 (69 clusters at 80% id.) | 0 of 72 (58 clusters at 80% id.) |
| Higher-order structural test | AlphaFold 3 *C*<sub>6</sub> hexamers (4,716–4,956 aa) | Rebuilt (3*Z*)-PEB explicit-solvent MD |
| Key low-identity benchmark | 51–64% id.: TM 0.973–0.986, *F*<sub>nat</sub> 56–73% | 1.16–1.86 Å C*α*; 11/37 3×50 ns pass |

### 2.5 Low-identity tail nozzle monomers and *C*_6_ hexameric interface recovery

PS3-1_39 is the 826-residue tail nozzle (PHROG 457) of *Pseudomonas* phage PS3-1 (GenBank accession PZ627564.1, 43,010 bp), whose ESMFold monomer has mean pLDDT 82.5 and min-TM 0.823 against the 790 observed residues of chain s in the *Escherichia* phage T7 cryo-EM hexamer 7BOY, despite sharing only 23.1% global sequence identity [6]. At step 175 (0.84 epoch) of cluster-balanced adaptation, all 72 draws generated at the masked PS3-1_39 locus are distinct, partition into 69 clusters at 80% identity and include zero exact copies (Fig. 3b). Across the 72 draws, reweighting redundant pretraining clusters lowers median global identity to the nearest adaptation-set protein from 88.1% to 53.0% (a median paired reduction of −27.9 percentage points per seed), while backbone agreement remains tight against both the 7BOY cryo-EM subunit (median min-TM 0.874, median C*α* RMSD 3.32 Å; 50 of 72 draws ≥0.80 and 66 of 72 ≥0.50) and the withheld native PS3-1_39 monomer (median min-TM 0.850; 66 of 72≥0.50). Held-out general-corpus negative log-likelihood shifts by +0.008 nats per residue (2.36616 to 2.37418).

**Figure 3:**
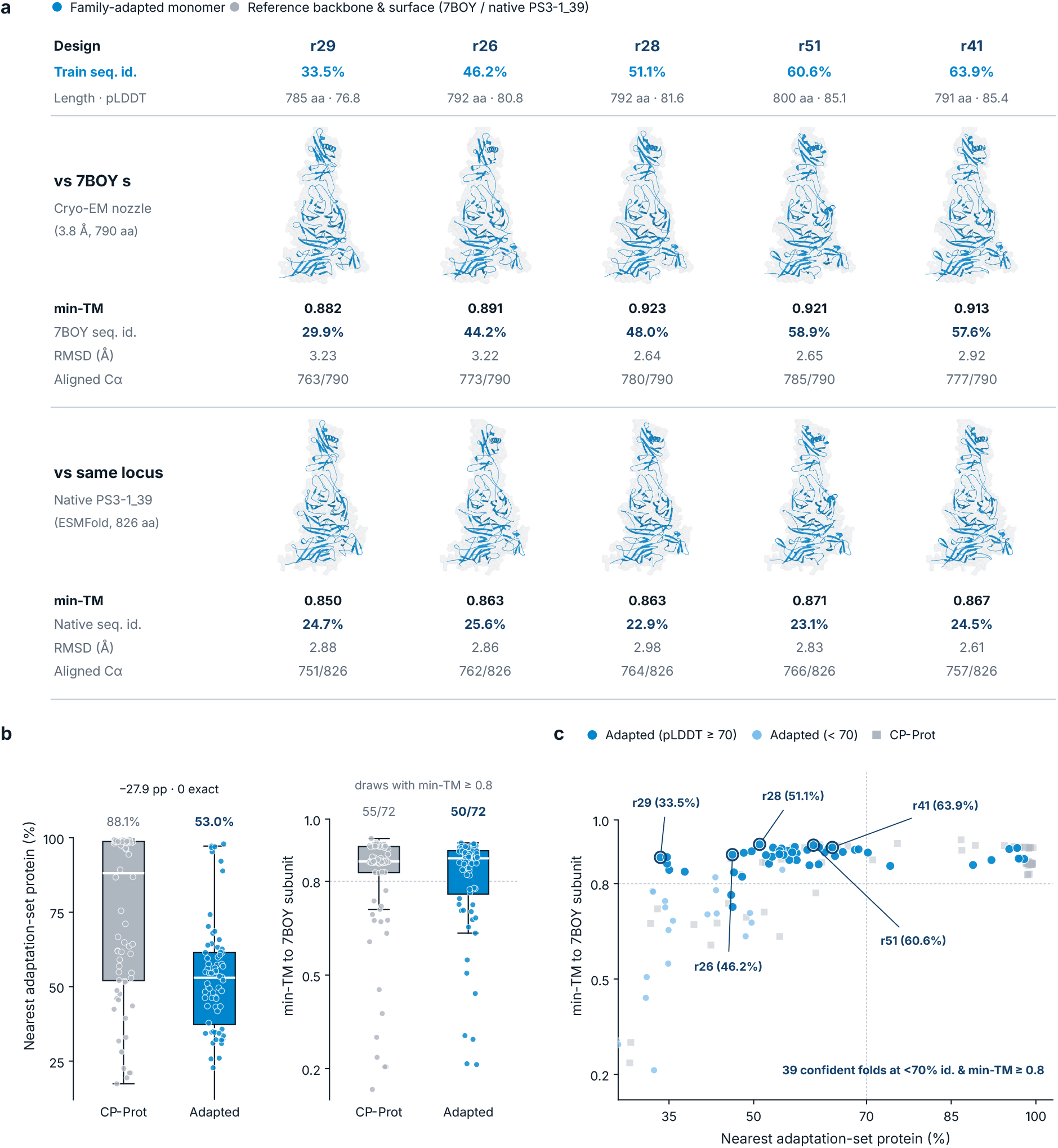
Subunit fold conservation across 800-residue tail nozzles at 33.5–63.9% sequence identity. (a) Five representative family-adapted monomers (blue ribbons) spanning 33.5–63.9% global identity to the nearest adaptation-set protein, superimposed onto the 3.8-Å cryo-EM 7BOY nozzle subunit (top row; gray ribbon and translucent surface, 790 aa) and the withheld natural PS3-1_39 prediction at the same locus (bottom row; 826 aa) on shared cameras. Alignment metrics underneath each column report min-TM, global sequence identity to that structural reference, C*α* RMSD and aligned C*α* count. (b) Paired 72-draw distributions at masked PS3-1_39 comparing pretrained CP-Prot (gray) and the cluster-balanced family-adapted model (blue) on nearest adaptation-set identity and 7BOY subunit min-TM; equalizing weights across 95% clusters shifts generation away from overrepresented pretraining clades while retaining subunit fold accuracy. The dashed line marks min-TM 0.80. (c) Joint distribution of adaptation-set identity and 7BOY min-TM across all 72 paired draws per model; dashed lines mark 70% identity and min-TM 0.80 (39 confident folds lie at *<*70% identity and min-TM ≥0.80).

Crucially, 39 of the 48 high-confidence nozzle folds (pLDDT ≥70, 7BOY min-TM ≥0.80) lie below 70% adaptation-set identity and share only 22.5–28.5% global identity with native PS3-1_39 at the target locus (Fig. 3a,c). Even at the low-identity extreme, complex multi-domain *β*-propeller and distal tube geometries are preserved at near-atomic precision: design r29 (785 aa, pLDDT 76.8) shares 33.5% identity with its closest adaptation-set neighbor, 29.9% with 7BOY and 24.7% with native PS3-1_39, yet aligns across 763 of 790 7BOY C*α* atoms at min-TM 0.882 (RMSD 3.23 Å) and across 751 of 826 native C*α* atoms at min-TM 0.850 (2.88 Å). Similarly, r66 (34.6% adaptation-set identity) reaches 7BOY min-TM 0.883 (3.18 Å), r26 (46.2% adaptation-set, 25.6% native identity) reaches 7BOY min-TM 0.891 (3.22 Å across 773/790 C*α*, pLDDT 80.8), and r28, r51 and r41 (51.1%, 60.6% and 63.9% adaptation-set identity; 22.9–24.5% native identity) reach 7BOY min-TM values of 0.923, 0.921 and 0.913 with C*α* RMSDs of 2.64–2.92 Å across 777–785 of 790 residues; against native PS3-1_39, the five gallery designs align across 751–766 of 826 residues at min-TM 0.850–0.871 (2.61–2.98 Å RMSD; Fig. 3a).

Because a functional nozzle operates as a closed *C*_6_ ring of roughly 37,500 heavy atoms that forms the phage DNA-ejection channel, we folded nine adapted designs as template-free six-chain AlphaFold 3 complexes [15]: seven low-identity designs spanning 51.1–63.9% adaptation-set identity (r28, r61, r19, r46, r51, r48 and r41), alongside the highest-pLDDT monomer (r04, 92.1% identity) and the monomer closest to native PS3-1_39 (r42, 88.9% identity), plus template-free six-chain controls for natural PS3-1_39 and natural T7 gp12 (Fig. 4a–c and Supplementary Fig. S1). All seven low-identity designs assembled into symmetric *C*_6_ rings (ipTM 0.72–0.77) that superimposed onto the intact 4,740-residue 7BOY hexamer with reference-normalized US-align TM-scores of 0.973–0.986 and whole-hexamer C*α* RMSDs of 1.87–2.64 Å, recovering 56.3–73.0% of the 1,353 experimental 5-Å inter-chain heavy-atom contacts (fraction of native contacts, *F*_nat_; Fig. 4a,c). Design r51 (60.6% adaptation-set identity, 58.9% 7BOY identity, 23.1% native identity) achieved a whole-hexamer TM-score of 0.986 and 1.87 Å RMSD (interface C*α* RMSD 1.75 Å, *F*_nat_ 67.2%), while r41 (63.9% adaptation-set identity, 57.6% 7BOY identity, 24.5% native identity) recovered 73.0% of experimental contacts (988/1,353) at 1.73 Å interface C*α* RMSD with zero inter-chain heavy-atom clashes below 2 Å (Fig. 4a,b). Even r28, at 51.1% adaptation-set and 22.9% native identity, reached hexamer TM 0.973, whole RMSD 2.64 Å and *F*_nat_ 56.3% with zero clashes.

**Figure 4:**
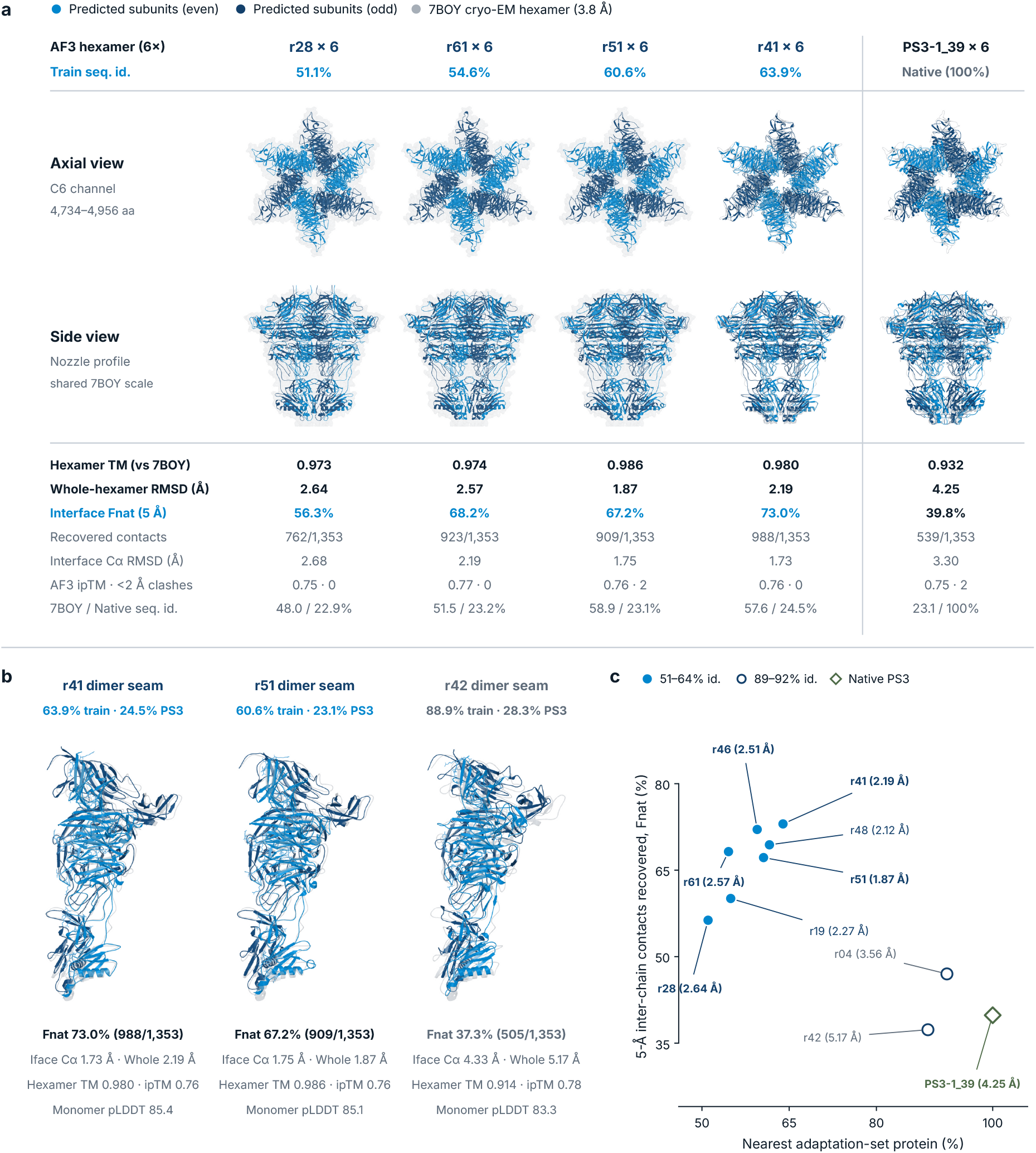
Assembly of 4,800-residue *C*_6_ hexamers and atomic interface recovery across low-identity nozzle designs. (a) Template-free AlphaFold 3 six-chain assemblies of four low-identity designs (r28, r61, r51 and r41; 51.1–63.9% adaptation-set identity, 22.9–24.5% identity to native PS3-1_39) alongside the natural PS3-1_39 hexamer control (rightmost column), superimposed onto the 3.8-Å cryo-EM 7BOY hexamer (gray, 4,740 aa) in axial and side views on one shared scale. Alternating predicted subunits are colored in primary and deep blue to resolve subunit boundaries; rows below list US-align hexamer TM, whole-complex and interface C*α* RMSDs, 5-Å heavy-atom contact recovery (*F*_nat_), AF3 ipTM, clash count and global sequence identities. (b) Adjacent-subunit interface close-ups mapped onto 7BOY chains s–t, displaying inter-chain side chains within 4.5 Å as sticks for r41 (63.9% id., *F*_nat_ 73.0%), r51 (60.6% id., whole RMSD 1.87 Å) and high-identity r42 (88.9% id., *F*_nat_ 37.3%). (c) Inter-chain contact recovery versus nearest adaptation-set identity across all nine design hexamers and natural PS3-1_39; labels give whole-hexamer RMSD.

By contrast, the two high-identity monomers r04 and r42 yielded lower 7BOY contact recovery (47.0% and 37.3%; whole-hexamer RMSDs 3.56 Å and 5.17 Å), despite r42 having the highest AF3 ipTM (0.78; Fig. 4b,c). Folding the two natural controls under the identical six-chain protocol clarifies the structural basis of this split: natural T7 gp12 (the 7BOY sequence) gave ipTM 0.74 and 1.49 Å whole-hexamer C*α* RMSD (99.6% of C*α* within 4 Å), whereas divergent 826-residue natural PS3-1_39 (23.1% identical to 7BOY) formed a confident *C*_6_ ring (ipTM 0.75, pTM 0.77) with reference-normalized TM 0.932, whole RMSD 4.25 Å, interface C*α* RMSD 3.30 Å and 39.8% overlap (539/1,353) with 7BOY’s inter-chain contacts (Fig. 4a,c). Natural PS3-1_39 and the high-adaptation-identity draws r04 and r42 (only 23.7–25.4% identical to 7BOY and 23.1–28.3% to PS3-1_39) belong to non-T7 clades within PHROG 457 whose *C*_6_ rings adopt a shifted inter-subunit packing relative to T7. Conversely, equalizing cluster weights enables the adapted model at the masked PS3-1_39 locus to sample the T7-like structural branch far from any single natural exemplar (51.1–63.9% adaptation-set identity, 48.0–60.2% 7BOY identity), preserving canonical 7BOY ring interfaces without inter-chain clashes.

### 2.6 CpeT *β*-barrel recovery and explicit-solvent chromophore stability

Natural P-HM1 CpeT adopts a compact conical *β*-barrel (1.8-Å crystal structure 5HI8, chain A, 134 residues) whose internal cavity cradles the linear tetrapyrrole phycoerythrobilin [7]. Across six held-out genomic contexts (12 draws per locus), crystal fold matches rose from 0/72 before adaptation (median min-TM 0.292) to 71/72 afterward (median min-TM 0.716), while matches to the natural prediction at the same locus reached 72/72 (median min-TM 0.813) and median ESMFold pLDDT rose from 30.8 to 71.8 (Fig. 5c). All 72 generated sequences are distinct, form 58 clusters at 80% identity and include zero exact copies (median adaptation-set identity 49.7%). Among the 37 draws combining a crystal match with mean pLDDT≥70, five fall below 50% adaptation-set identity (down to 38.7%), fifteen lie between 50% and 80%, and seventeen lie at or above 80% (against an adaptation set of 155 proteins that already contains five of the six natural reference sequences verbatim and the sixth, Syn19, at 97.39% identity).

**Figure 5:**
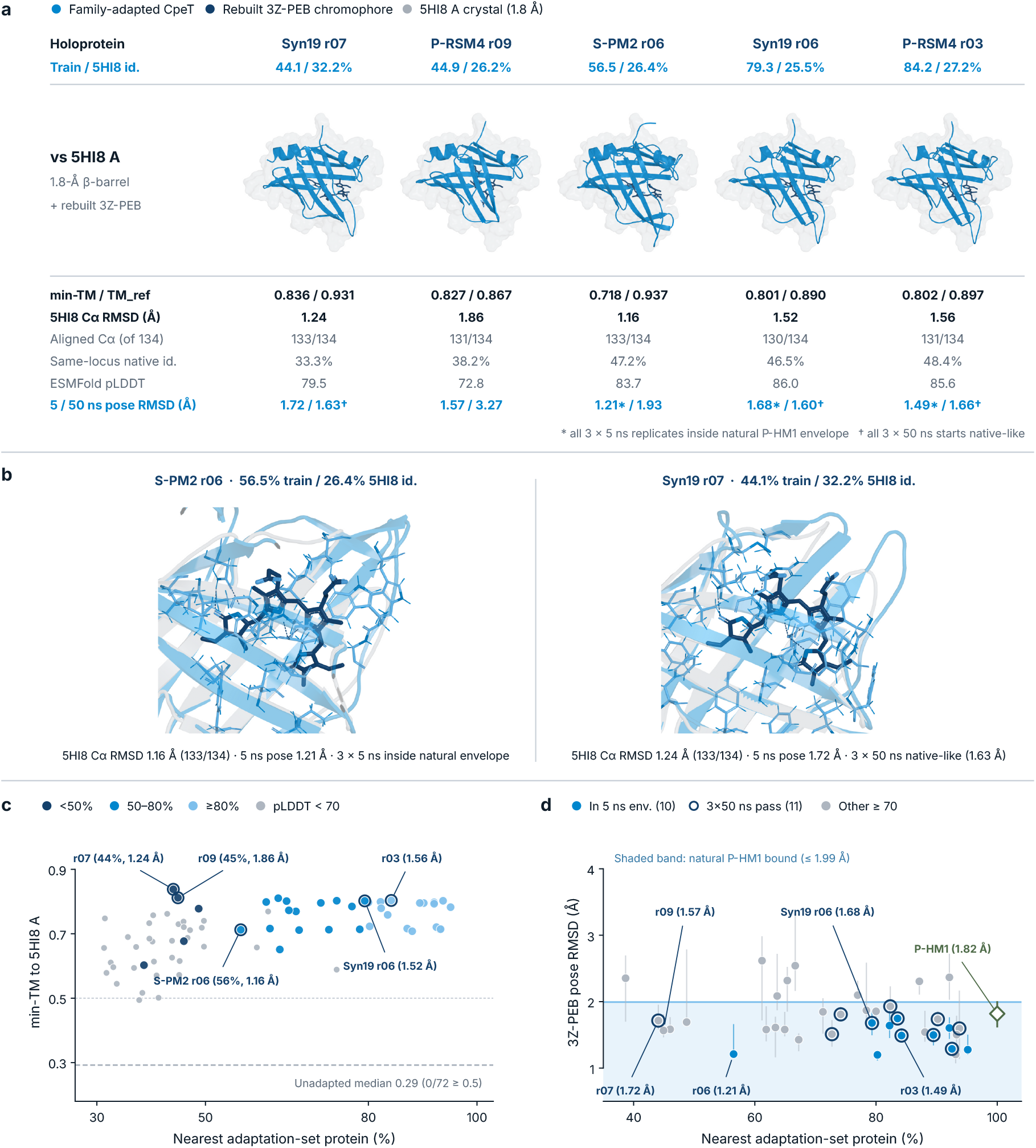
Low-identity CpeT *β*-barrels, atomic (3*Z*)-phycoerythrobilin pockets and explicit-solvent dynamics. (a) Five rebuilt CpeT–(3*Z*)-PEB holoprotein complexes spanning 44.1–84.2% adaptation-set identity (25.5–32.2% identity to crystallographic 5HI8 chain A), superimposed onto 5HI8 A (gray ribbon and surface, 134 aa) on one shared camera with the rebuilt (3*Z*)-PEB chromophore in deep-blue sticks. Rows below report Boltz-2 holoprotein C*α* alignment metrics against 5HI8 A, same-locus native sequence identity, monomer ESMFold pLDDT, and median 5 ns / 50 ns chromophore pose RMSDs (*, 3×5 ns envelope; †, 3×50 ns multi-pose pass). (b) Rebuilt (3*Z*)-PEB binding pockets of S-PM2 r06 (56.5% train / 26.4% 5HI8 id.; 1.16 Å C*α* RMSD) and Syn19 r07 (44.1% train / 32.2% 5HI8 id.; 1.24 Å C*α* RMSD, 3×50 ns median pose RMSD 1.63 Å), showing 4.0-Å pocket side chains and≤3.4-Å polar contacts. (c) Monomer ESMFold crystal min-TM versus adaptation-set identity across all 72 adapted draws alongside the unadapted median baseline (0/72 matches). (d) Chromophore pose RMSD across the final 2.5 ns of three 5 ns explicit-solvent replicates (bars span replicate min–max) for all 37 confident complexes and natural P-HM1 (diamond; shaded band marks the 1.99-Å natural upper bound), with open deep-blue rings marking the 11 designs that pass all three independent 50 ns starting poses.

To evaluate ligand accommodation at atomic detail, we predicted phycoerythrobilin holocomplexes with Boltz-2 [16] for all 37 confident designs and natural P-HM1, rebuilt the physiological (3*Z*)-phycoerythrobilin isomer in place (*R/R* stereocenters and *Z/Z/Z* methine double bonds), and aligned the resulting complexes onto 5HI8 chain A (Fig. 5a,b). Despite sharing only 25.5–32.2% global sequence identity with crystallographic 5HI8 A (and 33.3–48.4% with the native CpeT at their own source locus), representative designs across every similarity band reproduced the 134-residue crystal barrel to 1.16–1.86 Å C*α* RMSD over 130–133 aligned residues (TM_ref_ 0.867–0.937; min-TM 0.718–0.836; Fig. 5a). In the *<*50% adaptation-set tier, Syn19 r07 (44.1% adaptation-set, 32.2% 5HI8 A identity) achieved min-TM 0.836 (TM_ref_ 0.931) and 1.24 Å C*α* RMSD across 133/134 residues, while P-RSM4 r09 (44.9% adaptation-set, 26.2% 5HI8 A identity) achieved min-TM 0.827 and 1.86 Å RMSD across 131/134 residues. In the intermediate tier, S-PM2 r06 (56.5% adaptation-set, 26.4% 5HI8 A identity; ESMFold pLDDT 83.7) matched 133 of 134 crystal C*α* atoms at 1.16 Å RMSD (TM_ref_ 0.937; min-TM 0.718 owing to N/C-terminal extensions in the 177-aa S-PM2 scaffold) while forming a dense network of polar contacts to the pyrrole rings and propionate groups of (3*Z*)-PEB (Fig. 5b).

Unrestrained explicit-solvent molecular dynamics tested whether these low-identity barrels lock the rebuilt (3*Z*)-PEB chromophore in place without pocket restraints [17, 18]. Across the last 2.5 ns of three independent 5 ns production replicates per system, every saved frame of all 37 designs maintained pocket occupancy, and 10 designs stayed strictly inside the natural P-HM1 control envelope simultaneously on ligand-center displacement, heavy-atom pose RMSD (≤1.99 Å) and retained contacts in every replicate, including S-PM2 r06 (56.5% identity; pose RMSD 1.21 Å, range 1.20–1.65 Å), Syn19 r06 (79.3% adaptation-set, 25.5% 5HI8 A identity; 1.52 Å backbone RMSD; pose RMSD 1.68 Å), Syn9 r08 (27.8% native identity; pose RMSD 1.20 Å) and P-RSM4 r03 (84.2% adaptation-set, 27.2% 5HI8 A identity; 1.56 Å backbone RMSD; pose RMSD 1.49 Å; Fig. 5a,d). Extending the same 37 designs and natural P-HM1 to three distinct Boltz-2 starting poses of 50 ns each (114 trajectories, 5.70 *µ*s of production sampling; Supplementary Table S13), every design maintained pocket occupancy on all saved frames and 34 of 37 preserved intact *R/R* and *Z/Z/Z* chromophore stereochemistry across all 3,000 frames (the remaining three showed transient excursions only at a secondary conjugated double bond while retaining the physiological 3*Z* bond and both *R* stereocenters). Crucially, 11 of 37 designs (44.1–93.8% adaptation-set identity; five passing both the 5 ns and 50 ns screens and six passing under three-start 50 ns sampling) met every native-like 50 ns bound across all three starting poses, including low-identity Syn19 r07 (44.1% adaptation-set, 32.2% 5HI8 A identity; 50 ns median pose RMSD 1.63 Å, range 1.32–2.16 Å, cross-start RMSD 1.98 Å), Syn1 r05 (72.7% identity; 1.51 Å, cross-start 0.89 Å), Syn19 r06 (79.3% identity; 1.60 Å), P-RSM4 r03 (84.2% identity; 1.66 Å) and Syn1 r02 (93.8% adaptation-set, 23.1% same-locus native identity; 1.30 Å). Comparing the two timescales illustrates how multi-pose trajectories sharpen selection: Syn19 r07 missed the single-pose 5 ns center-shift bound (0.94 versus 0.74 Å) yet converged within natural P-HM1’s multi-pose envelope across all three 50 ns starts (0.47–0.85 versus 1.37 Å), whereas S-PM2 r06 passed 5 ns (1.21 Å) and remained native-like in two 50 ns starts (1.43 and 1.93 Å) before shifting to 2.76 Å in the third.

## 3 Methods

### 3.1 Public protein corpus and family annotation

We used CPD_pro, a collection of proteins linked to 571,595 public phage genomes or contigs assembled from 32 sources, including RefSeq, INPHARED, the Metagenomic Gut Virus catalogue and IMG/VR. Coding sequences were called uniformly with pyrodigal-gv [19]. Identical translations were collapsed into one protein entry while each occurrence retained its coordinates, strand and parent record. The catalogue comprised 33,094,139 distinct proteins before model-input filtering.

For model records we retained proteins of 30–1,024 residues with at most 1% nonstandard residues. Within each partition, eligible coding sequences from a parent were sorted by coordinate and grouped into one record. The record can therefore span a gene removed by filtering or assigned to another partition. The training partition contained 559,361 parent records, 36,782,006 protein occurrences and 7,523,769,143 tokens. A distinct protein can occur at multiple loci.

Proteins were clustered with MMseqs2 13.45111 at 90%, 50% and 30% identity [20]; the same release provided all sequence searches reported below. Entire 30% clusters were assigned to family holdouts.

Among the remaining proteins, those found only in held-out parents formed the genome holdouts. The general generation panel used the combined validation pool. Family labels came from PHROG [21]. An unambiguous exact match to a registered family member took priority. Otherwise assignments used direct sequence-search evidence and agreement within the protein cluster. Ties or conflicting evidence retained an unresolved family label. When all candidate families shared a functional category, the broader category could be retained. These rules assigned a family to 9,748,654 distinct proteins and a known functional category to 7,071,893 (excluding PHROG’s “unknown function” class). The model vocabulary included 8,676 named families. Proteins with unresolved function contributed amino acid sequence to the corpus.

### 3.2 Protein representation and fill-in-the-middle objective

CP-Prot is a 12-layer autoregressive Transformer with 107,387,328 parameters, hidden width 768, grouped-query attention (12 query heads and 4 key–value heads with QK-normalization and rotary position embeddings, *θ* = 10,000) and SwiGLU feed-forward blocks (intermediate width 3,072 in layers 1–11 and 1,536 in layer 12, with linear biases enabled to prevent dead-unit collapse). Each record encodes proteins in genomic order. Every coding sequence begins with a gene-start marker and six condition tokens drawn from a dedicated embedding table: PHROG family (8,676 named families plus other, no-hit and unspecified states), functional category (nine functional classes and PHROG’s “unknown function” class, plus unresolved and unspecified states), length bin (16 log-spaced bins across 30–1,024 residues plus unspecified), coding strand, intergenic spacing (8 bins plus unspecified) and a reserved host slot. Single-residue amino acid tokens and a gene-end delimiter follow. Although the input vocabulary spans all condition and sequence symbols, the tied autoregressive readout projects onto only 23 output tokens (20 canonical amino acids, `X`, gene-end and span-end, scaled by 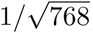), ensuring valid protein sequences during decoding. The reserved host slot was held at its unspecified token throughout pretraining and evaluation, and intergenic regions enter solely through the discretized spacing bins.

For FIM, a contiguous span of complete coding sequences is withheld (80% FIM probability, 15% per-field condition dropout). The left and right genomic flanks are presented in their original order after `[prefix]` and `[suffix]` delimiters, and a `[middle]` delimiter introduces the withheld span, whose amino acids are predicted from left to right. Pretraining ran for 100,000 steps on 4,096-token windows (global batch size 60; 2,000-step linear warmup; Muon [22] at peak learning rate 2 × 10^−2^ on matrix weights and AdamW at 3 × 10^−4^ on embeddings, normalizations and biases; weight decay 0.05, held at zero on feed-forward matrices for the first 4,000 steps and ramped linearly over 2,000 steps) with an auxiliary 400-class head predicting the next two canonical amino acids (loss weight 0.1). A subsequent 10,000-step cosine-annealing phase trained on uncropped whole-genome records (up to 353,050 tokens; global batch size 16), weighting the withheld span at twice the flanking tokens while retaining the 2-mer auxiliary loss (0.1) and adding a tied next-family cross-entropy loss (0.02) at labeled gene-start markers. For the general generation benchmark, both arms received identical flanks, locus geometry (strand, length bin and intergenic spacing) and paired random seeds; one supplied the recorded target family and functional category, and the other set those two fields to their unspecified tokens. A separate same-label retrieval control drew distinct training proteins carrying the requested family label and used the same PHROG scoring rule.

### 3.3 Evaluation panels and statistical units

All reported generation used temperature 0.8, top-*k* 20 and top-*p* 0.95. Paired arms and paired conditions reused the same seeds.

For generated proteins, the top PHROG search assignment was compared with the requested family. Queries without a hit remained in the denominator. A category-level score counted a hit whose family belongs to the same PHROG functional category as the requested family. For next-family prediction, we selected 512 held-out records with at least three informative family labels and scored the family ranking at labeled gene boundaries. The baseline ranked families by their frequency in training. For the neighborhood control, 64 held-out natural targets grouped into 32 same-family pairs were each scored with their immediate single-gene flanks (one adjacent gene on each side), their complete available parent record, or full flanks whose gene order was independently shuffled within each side. Intervals were obtained by resampling the 32 target pairs 10,000 times.

### 3.4 Case collections and structural evaluation

Both specialist adaptations started from the same pretrained CP-Prot checkpoint and used whole parent records, loss computed on the withheld span only, a global batch size of 16, and peak learning rates of 2×10^−4^ (Muon) and 1×10^−5^ (AdamW). Sampling for every reported draw used temperature 0.8, top-*k* 20 and top-*p* 0.95 with paired seeds across pretrained and adapted checkpoints.

The tail nozzle collection comprises PHROG 457 proteins with a complete coding sequence and complete parent record: 6,079 loci and 5,858 distinct sequences across public `CPD_pro` records and 18 sequenced *Pseudomonas* phages, including *Pseudomonas* phage PS3-1 (GenBank accession PZ627564.1, 43,010 bp). To prevent dense local neighborhoods in large phage families from dominating gradient updates, sequences were grouped into connected components at 95% global Needleman–Wunsch identity (3,354 clusters), and each epoch sampled at most one locus per cluster while rotating cluster representatives across epochs. Because the pretrained model already folds PHROG 457 monomers, adaptation required less than a single pass over the deduplicated clusters (step 175, 0.84 epoch), evaluated across 72 paired seeds at the masked natural PS3-1_39 locus.

For CpeT, the six natural proteins characterized by Gasper et al. supplied the sequence references (P-HM1, Syn1, Syn9, Syn19, S-PM2 and P-RSM4) [7]. MMseqs2 searches with those six references identified 139 distinct proteins and PHROG family 488 identified 143; their union contained 155 distinct proteins across 168 genomic occurrences. Because this collection is compact and unadapted CP-Prot produces no CpeT fold matches, family adaptation trained across all 168 occurrences with one to three consecutive coding sequences withheld for 140 steps (13.33 epochs). Evaluation generated 12 paired draws at each of the six masked source loci (72 draws per model) with genomic flanks, family, functional category and native length bin supplied.

We used ESMFold v1 [23] at float32 precision for single-chain predictions (≤1,000 residues) and report mean per-residue pLDDT on a 0–100 scale. Monomer structural similarity was computed with TM-align [24] via `tmtools` 0.3.0; we report both C*α* RMSD over aligned residues and the smaller of the query- and reference-normalized TM-scores (min-TM, match threshold 0.5). Global sequence identity throughout all panels and tables was computed with Biopython `PairwiseAligner` in global Needleman–Wunsch mode (BLOSUM62, gap open −10, gap extend −0.5), dividing identical positions by total alignment columns including terminal gaps. Against the 33-million-protein pretraining corpus in the general panel, candidate neighbors were first retrieved by MMseqs2 before global Needleman–Wunsch alignment (48 of 400 draws returned no MMseqs2 hit); distances in the nozzle and CpeT sections were aligned exhaustively against the corresponding family adaptation set, alongside explicit global identities to experimental chains (7BOY chain s, 5HI8 chain A) and withheld native locus sequences.

### 3.5 Hexamer assembly and interface recovery

Nine nozzle designs (the seven low-identity sequences spanning 51.1–63.9% adaptation-set identity, plus high-identity monomer controls r04 and r42) and the two natural controls (PS3-1_39 and T7 gp12) were folded on AlphaFold 3 as six copies of one sequence with structural templates disabled, retaining the top-ranked model [15]. Whole-hexamer superpositions onto experimental 7BOY (chains s–x, 790 observed residues per chain, 4,740 residues total) were computed with US-align in oligomer mode [6, 25]. Subunit correspondence for contact scoring was assigned by Hungarian matching of C*α* centroids, and residue equivalence by TM-align. An experimental inter-chain contact was defined as any cross-chain residue pair with heavy atoms within 5 Å (1,353 pairs across 7BOY); *F*_nat_ is the fraction of those contacts whose aligned design residues also have heavy atoms within 5 Å. Interface C*α* RMSD was evaluated over aligned interface residues in the US-align frame. For natural T7 gp12, whole-hexamer rigid-fit metrics were recorded prior to coordinate archival, whereas natural PS3-1_39 was scored through the full US-align and *F*_nat_ pipeline alongside the nine designs. All hexamer renders share the 7BOY US-align coordinate frame and one orthographic camera scale.

### 3.6 CpeT chromophore reconstruction and molecular dynamics

Boltz-2 with local family MSAs predicted phycoerythrobilin complexes for each of the 37 confident CpeT designs (pLDDT≥70) and natural P-HM1 [16]. Because predicted ligand coordinates did not enforce the physiological 3*Z* double bond, the (3*Z*)-phycoerythrobilin isomer (*R/R* stereocenters and *Z/Z/Z* methine bridges) was rebuilt in place before simulation. Explicit-solvent molecular dynamics used OpenMM 8.6 with Amber ff14SB for the protein, GAFF2/AM1-BCC dianion parameters for the chromophore, TIP3P water and∼0.15 M NaCl at 300 K and 1 bar [17, 18]. After 0.2 ns equilibration with positional restraints released to zero, three unrestrained 5 ns production replicates were run per system from independent initial velocities (4 fs time step with hydrogen-mass repartitioning). After aligning each saved frame onto the C*α* atoms of the starting 5-Å pocket residues, pocket occupancy was defined per frame as ligand-center displacement≤6 Å with ≥30% of starting 5-Å heavy-atom pocket-residue contacts retained. A design satisfied the natural 5 ns envelope only if every replicate maintained intact *R/R* and *Z/Z/Z* stereochemistry across all saved frames and its per-replicate medians over the final 2.5 ns stayed within the worst natural P-HM1 replicate simultaneously on center displacement (≤0.74 Å), heavy-atom pose RMSD (≤1.99 Å) and retained starting 5-Å contacts (≥78.6%; 10 of 37 designs). Longer 50 ns verification runs selected three distinct Boltz-2 starting poses matching the top-ranked disulfide state per system and ran 50 ns per pose under identical unrestrained settings (50 ps saving interval, 1,000 frames per trajectory). A design was scored as 50 ns native-like only if all three starting poses maintained pocket occupancy across all saved frames and intact *R/R* and *Z/Z/Z* stereochemistry across all 3,000 frames, their per-trajectory medians over the final 25 ns stayed within the worst natural P-HM1 trajectory simultaneously on center displacement (≤1.37 Å), heavy-atom pose RMSD (≤2.20 Å) and retained starting 5-Å contacts (≥74.1%), and the maximum pairwise heavy-atom RMSD among the three trajectories’ final-25-ns median ligand coordinates (after aligning onto the top-ranked starting pocket C*α* atoms) stayed within natural P-HM1 (≤2.17 Å). Holoprotein structural overlays in Fig. 5a,b were generated by C*α* TM-align of each rebuilt complex onto crystal reference 5HI8 chain A (residues 1–134).

## 4 Discussion

A protein locus is a unit that a model and an experiment can both act on. Holding the surrounding record fixed makes a generated protein comparable to one specific natural occupant, the same unit an engineering campaign exchanges. On that unit CP-Prot behaves as a conditional designer rather than as a retrieval index: it placed the requested family in nearly four of five draws, matched same-label retrieval on family accuracy while staying a median 40.7% identical to its closest training protein, and lost nearly all of that control when the target fields were withheld. Folding confidence and length control tracked the same switch, rising from 40 to 320 of 400 draws meeting both≤1,000 residues and pLDDT≥70 (eligible-subset medians 50.6 and 83.3, versus 87.6 for the natural proteins). While the genomic record strongly predicts which family belongs at a gene boundary (40.17% top-one accuracy), distant flanking genes added no measurable residue-level likelihood gain once local flanks and family identity were known.

Specialist adaptation demonstrates that genomic infilling can combine substantial sequence divergence with near-full-length structural conservation across both large oligomeric machines and small ligand-binding barrels. In the nozzle family, cluster-balanced sampling counteracted pretraining clade redundancy to push generated sequences down to 33.5% adaptation-set identity and ∼23–26% identity to the native occupant at the masked locus while retaining 800-residue monomer folds across 763–785 of 790 reference residues (min-TM 0.88–0.92) and assembling 4,800-residue *C*_6_ rings at 1.87–2.64 Å whole-hexamer RMSD. Notably, neither monomer pLDDT nor oligomer ipTM alone identified canonical T7-like interfaces: r42 had the highest ipTM (0.78) yet belonged to a non-T7 clade recovering only 37.3% of 7BOY inter-chain contacts, closely mirroring natural PS3-1_39 itself (39.8%), whereas seven designs from the T7-like branch at 51–64% adaptation-set identity recovered 56.3–73.0%. In CpeT, designs sharing barely one-quarter to one-third of their residues with crystallographic 5HI8 reproduced its 134-residue *β*-barrel within 1.16–1.86 Å C*α* RMSD across 130–133 residues, held a stereochemically rebuilt (3*Z*)-phycoerythrobilin chromophore at 1.20–1.75 Å pose RMSD in 5 ns screens, and converged within natural P-HM1 bounds across 50 ns trajectories from three independent starting poses in 11 of 37 confident designs (1.30–2.01 Å pose RMSD, down to 44.1% adaptation-set identity).

Adaptation entails a modest specialization shift outside the target family: mean residue negative log-likelihood on held-out general records moved from 2.36616 to 2.37418 after nozzle adaptation and to 2.42639 after CpeT adaptation, indicating that new target families should be adapted directly from the pretrained checkpoint (Supplementary Table S2). On the modeling side, the reserved host slot in the gene header provides a direct route to incorporate bacterial host determinants. Computationally, writing a low-identity protein whose predicted backbone aligns nearly end-to-end with natural references while preserving subunit interfaces or ligand pockets establishes structural plausibility at the chosen locus. Testing experimentally whether a redesigned nozzle assembles onto the PS3-1 portal–adaptor complex to yield infectious phages, and whether a redesigned CpeT binds (3*Z*)-phycoerythrobilin as a fluorescent holoprotein, will determine whether the rewritten part still works in its native system.

## Data and code availability

Public phage genomes and protein annotations derive from RefSeq, INPHARED, MGV, IMG/VR and PHROG [21]. The complete genome of *Pseudomonas* phage PS3-1 is available in GenBank under accession PZ627564.1, and experimental reference structures are available in the Protein Data Bank under accessions 7BOY and 5HI8. Draw-level metrics for all benchmarks, AlphaFold 3 assemblies and molecular dynamics screens are provided in the Supplementary Information. Source code for CreatiPhage-Prot is available on GitHub at https://github.com/dhnihaoya/CreatiPhage-Prot (Apache-2.0).

## Acknowledgements

We thank the teams behind PHROG, pyrodigal-gv, MMseqs2, ESMFold, TM-align, US-align, AlphaFold 3, Boltz-2 and OpenMM, and the authors of the T7 nozzle and ΦCpeT structural studies, for making their research and associated resources publicly available.

## Supplementary information

This document provides corpus, architecture and family-adaptation configurations for CreatiPhage-Prot (CP-Prot; Section S1), complete numerical breakdowns for the general benchmark (Section S2), monomer and AlphaFold 3 hexamer evaluations for the PHROG 457 tail nozzle (Section S3), locus- and draw-level structure and molecular dynamics tables for CpeT (Section S4), and methodological notes (Section S5).

## S1 Configuration

**Table S1:**
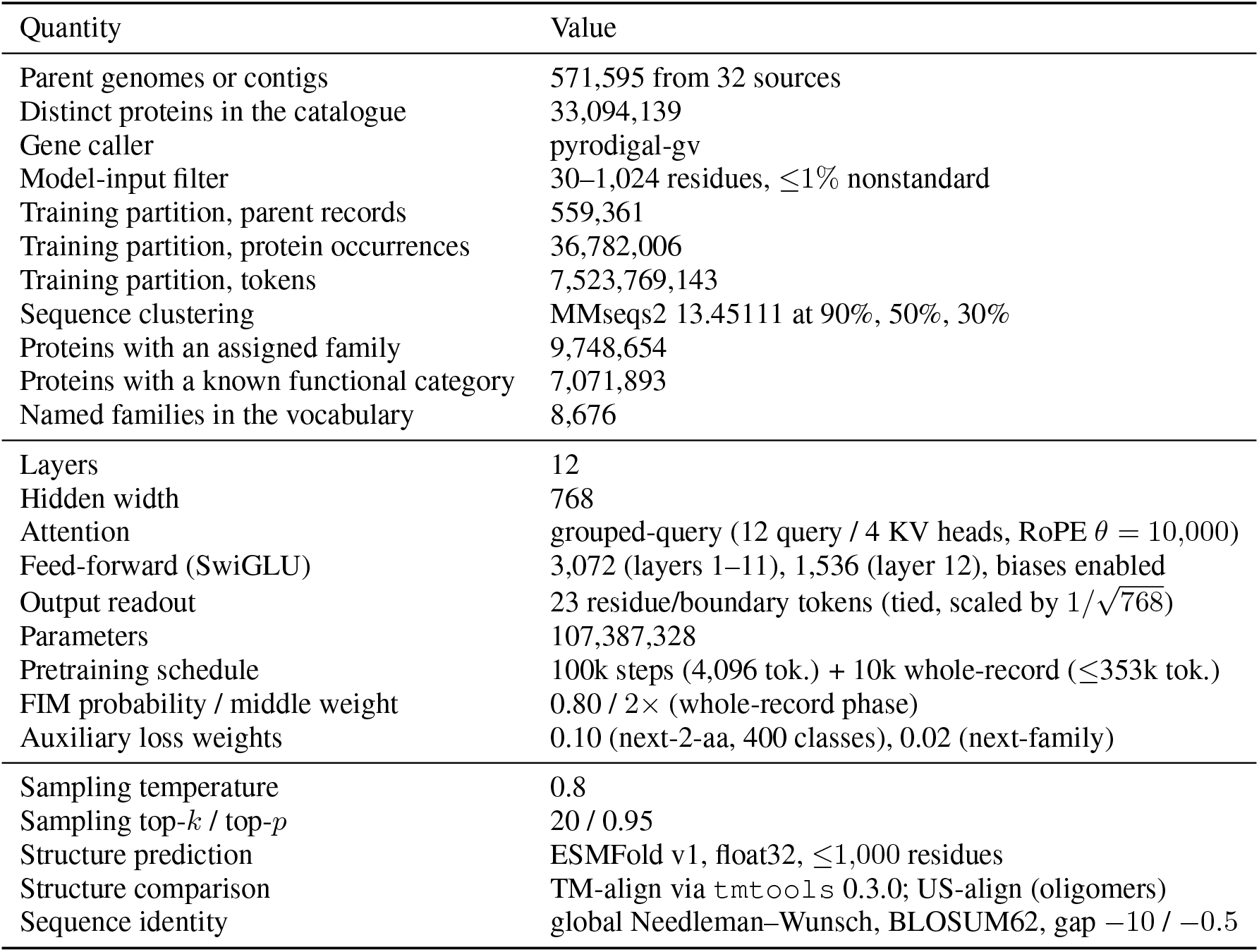
Corpus, model and sampling configuration. Counts refer to the public CPD_pro collection before and after the filter applied to model inputs. A distinct protein may occur at several loci, so occurrences exceed distinct proteins.

| Quantity | Value |
|---|---|
| Parent genomes or contigs | 571,595 from 32 sources |
| Distinct proteins in the catalogue | 33,094,139 |
| Gene caller | pyrodigal-gv |
| Model-input filter | 30–1,024 residues, ≤1% nonstandard |
| Training partition, parent records | 559,361 |
| Training partition, protein occurrences | 36,782,006 |
| Training partition, tokens | 7,523,769,143 |
| Sequence clustering | MMseqs2 13.45111 at 90%, 50%, 30% |
| Proteins with an assigned family | 9,748,654 |
| Proteins with a known functional category | 7,071,893 |
| Named families in the vocabulary | 8,676 |
| Layers | 12 |
| Hidden width | 768 |
| Attention | grouped-query (12 query / 4 KV heads, RoPE *θ* = 10,000) |
| Feed-forward (SwiGLU) | 3,072 (layers 1–11), 1,536 (layer 12), biases enabled |
| Output readout | 23 residue/boundary tokens (tied, scaled by 1/√768) |
| Parameters | 107,387,328 |
| Pretraining schedule | 100k steps (4,096 tok.) + 10k whole-record (≤353k tok.) |
| FIM probability / middle weight | 0.80 / 2× (whole-record phase) |
| Auxiliary loss weights | 0.10 (next-2-aa, 400 classes), 0.02 (next-family) |
| Sampling temperature | 0.8 |
| Sampling top-*k* / top-*p* | 20 / 0.95 |
| Structure prediction | ESMFold v1, float32, ≤1,000 residues |
| Structure comparison | TM-align via tmtools 0.3.0; US-align (oligomers) |
| Sequence identity | global Needleman–Wunsch, BLOSUM62, gap −10 / −0.5 |

**Table S2:** Family adaptation configuration and general-corpus likelihood cost. Both adaptations start from the same pretrained CP-Prot checkpoint. The last block reports mean negative log-likelihood per residue on held-out general records evaluated under one protocol.

|  | Tail nozzle (PHROG 457) | CpeT (PHROG 488) |
|---|---|---|
| Withheld unit | natural nozzle locus | 1–3 coding sequences |
| Loss | withheld region only |  |
| Global batch | 16 |  |
| Peak learning rate | 2 × 10<sup>−4</sup> (Muon), 1 × 10<sup>−5</sup> (AdamW) |  |
| Adaptation loci | 6,079 | 168 |
| Distinct proteins | 5,858 | 155 |
| Epoch sampling rule | ≤ 1 locus per 95% cluster (3,354 clusters) | all 168 loci |
| Steps evaluated | 175 | 140 |
| Epochs at that step | 0.84 | 13.33 |
| Residue NLL, before adaptation | 2.36616 |  |
| Residue NLL, after adaptation | 2.37418 | 2.42639 |
| Change | +0.00802 | +0.06023 |

## S2 General panel

**Table S3:** Per-family and per-locus outcome of the general panel. Eight PHROG families evaluated across 16 held-out loci (two loci per family, 25 draws per locus and arm; parent record ID and coding strand shown in parentheses). *Fam.* counts draws whose best PHROG hit is the requested family; *Cat.* counts draws whose hit belongs to the requested PHROG functional category; *Hit* counts draws returning any PHROG hit. Δ*Fam.* is the paired difference in requested-family hits between CP-Prot (target fields supplied) and same-label retrieval (CP-Prot minus retrieval; median *−*0.5, IQR *−*2.5 to +3.5, range *−*6 to +10 across the 16 loci). Queries without a hit remain in the denominator.

|  |  |  | Target fields supplied |  |  | Unspecified |  |  | Same-label retrieval |  |  |
| PHROG | Annotation | Unit | Fam. | Cat. | Hit | Fam. | Cat. | Hit | Fam. | Cat. | ΔFam. |
|---|---|---|---|---|---|---|---|---|---|---|---|
| 1 | integrase | 2 loci (50) | 46 | 50 | 50 | 0 | 0 | 3 | 27 | 45 | +19 |
|  | locus 1 (g54629, −) | 25 | 22 | 25 | 25 | 0 | 0 | 3 | 13 | 22 | +9 |
|  | locus 2 (g78473, −) | 25 | 24 | 25 | 25 | 0 | 0 | 0 | 14 | 23 | +10 |
| 62 | DNA helicase | 2 loci (50) | 40 | 41 | 46 | 0 | 0 | 4 | 39 | 39 | +1 |
|  | locus 1 (g19701, +) | 25 | 20 | 20 | 23 | 0 | 0 | 1 | 17 | 17 | +3 |
|  | locus 2 (g36056, +) | 25 | 20 | 21 | 23 | 0 | 0 | 3 | 22 | 22 | −2 |
| 94 | head maturation protease | 2 loci (50) | 45 | 45 | 45 | 0 | 0 | 5 | 48 | 48 | −3 |
|  | locus 1 (g180073, −) | 25 | 25 | 25 | 25 | 0 | 0 | 3 | 23 | 23 | +2 |
|  | locus 2 (g180280, +) | 25 | 20 | 20 | 20 | 0 | 0 | 2 | 25 | 25 | −5 |
| 105 | tail fiber assembly | 2 loci (50) | 42 | 48 | 49 | 2 | 9 | 18 | 47 | 50 | −5 |
|  | locus 1 (g180126, +) | 25 | 25 | 25 | 25 | 0 | 1 | 6 | 24 | 25 | +1 |
|  | locus 2 (g180150, +) | 25 | 17 | 23 | 24 | 2 | 8 | 12 | 23 | 25 | −6 |
| 216 | integrase | 2 loci (50) | 10 | 49 | 49 | 0 | 2 | 7 | 13 | 47 | −3 |
|  | locus 1 (g134597, −) | 25 | 2 | 24 | 24 | 0 | 0 | 3 | 5 | 23 | −3 |
|  | locus 2 (g180028, +) | 25 | 8 | 25 | 25 | 0 | 2 | 4 | 8 | 24 | +0 |
| 864 | DNA primase | 2 loci (50) | 40 | 43 | 43 | 0 | 5 | 6 | 47 | 50 | −7 |
|  | locus 1 (g180104, −) | 25 | 22 | 23 | 23 | 0 | 2 | 2 | 24 | 25 | −2 |
|  | locus 2 (g180350, +) | 25 | 18 | 20 | 20 | 0 | 3 | 4 | 23 | 25 | −5 |
| 1802 | radical SAM protein | 2 loci (50) | 43 | 44 | 44 | 0 | 1 | 11 | 35 | 41 | +8 |
|  | locus 1 (g180090, +) | 25 | 22 | 23 | 23 | 0 | 0 | 6 | 18 | 22 | +4 |
|  | locus 2 (g180209, −) | 25 | 21 | 21 | 21 | 0 | 1 | 5 | 17 | 19 | +4 |
| 3022 | DNA primase | 2 loci (50) | 47 | 50 | 50 | 0 | 6 | 8 | 49 | 50 | −2 |
|  | locus 1 (g180351, +) | 25 | 23 | 25 | 25 | 0 | 3 | 4 | 24 | 25 | −1 |
|  | locus 2 (g180944, +) | 25 | 24 | 25 | 25 | 0 | 3 | 4 | 25 | 25 | −1 |
| All 16 loci |  | 400 | 313 | 370 | 376 | 2 | 23 | 62 | 305 | 370 | +8 |

**Table S4:**
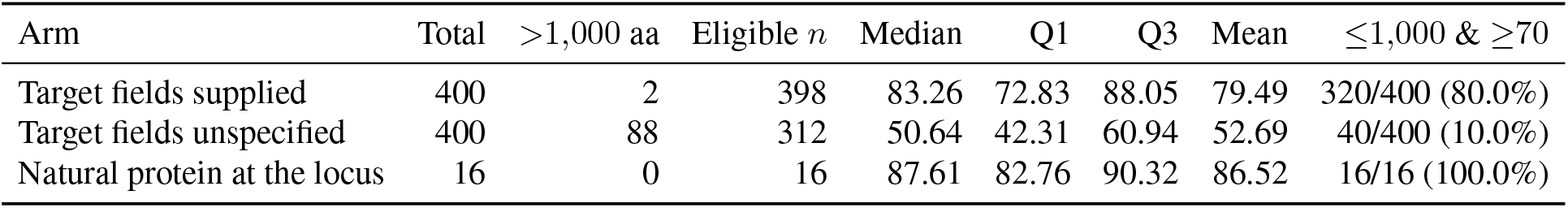
Folding confidence and length-limit eligibility by arm. ESMFold v1 folds proteins up to 1,000 residues; 2 of 400 conditioned draws and 88 of 400 unspecified draws exceeded that limit, leaving eligible subsets of *n* = 398 and *n* = 312 for the pLDDT summary statistics (Q1 and Q3 are lower and upper quartiles). The rightmost column reports draws meeting both *≤*1,000 residues and mean pLDDT *≥*70 over the full arm denominator.

**Table S5:** Distance from training and paired 400-draw joint outcomes. Top: global Needleman–Wunsch identity to the closest training protein across the 352 CP-Prot draws returning an MMseqs2 hit (one exact copy) and all 400 same-label retrieval draws (all 100% identical). Bottom: cross-tabulation of all 400 paired draws by top-1 family correctness and weak Pareto dominance over binary family accuracy and training distance (1 - identity) on the 352 pairs with a detected training hit. Of the 327 weak-Pareto CP-Prot pairs, 297 are correct-family draws (*<*100% identity; 244 both correct, 53 CP-Prot only) and 30 are pairs in which neither arm returned the requested top-1 family (0 = 0 on family, *<*100% versus 100% identity). Combined with the 16 correct-family draws lacking any detectable MMseqs2 training hit, all 313 of 313 correct-family CP-Prot draws are non-identical to training, versus 0 of 400 for retrieval.

| Source | *n* | Median | Q1 | Q3 | < 50% | = 100% |
|---|---|---|---|---|---|---|
| CP-Prot | 352 | 40.7 | 33.2 | 62.5 | 221 | 1 |
| Same-label retrieval | 400 | 100.0 | 100.0 | 100.0 | 0 | 400 |
| Paired family outcome | CP-Prot Pareto | Trade-off | Ret. Pareto | No train hit | Total |  |
| Both family-correct | 244 | 0 | 0 | 11 | 255 |  |
| CP-Prot only family-correct | 53 | 0 | 0 | 5 | 58 |  |
| Retrieval only family-correct | 0 | 24 | 1 | 25 | 50 |  |
| Neither family-correct | 30 | 0 | 0 | 7 | 37 |  |
| All 400 pairs | 327 | 24 | 1 | 48 | 400 |  |

**Table S6:** Next-family prediction. Family ranking at labeled gene boundaries in 512 held-out records, with the target family hidden. The baseline ranks families by their frequency in training. Averaged equally over the 3,166 families rather than over positions, top-one accuracy is 32.83%.

| Measure | Source | Correct | Positions | % |
|---|---|---|---|---|
| Top 1 | CP-Prot | 5513 | 13724 | 40.17 |
| Top 1 | Training frequency | 40 | 13724 | 0.29 |
| Top 5 | CP-Prot | 7304 | 13724 | 53.22 |
| Top 5 | Training frequency | 179 | 13724 | 1.30 |

**Table S7:** Neighborhood control at residue resolution. Mean paired difference in residue negative log-likelihood across 64 natural targets grouped into 32 same-family pairs whose sequence and family are held fixed, with 95% percentile intervals from 10,000 resamples of the 32 pairs. A positive value favors the full, correctly ordered neighborhood; both intervals contain zero.

| Contrast | Pairs | Mean | 95% interval |  |
|---|---|---|---|---|
| Local minus full | 32 | -0.0129 | -0.0392 | +0.0082 |
| Shuffled minus full | 32 | -0.0024 | -0.0074 | +0.0020 |

## S3 Tail nozzle

**Figure S1:**
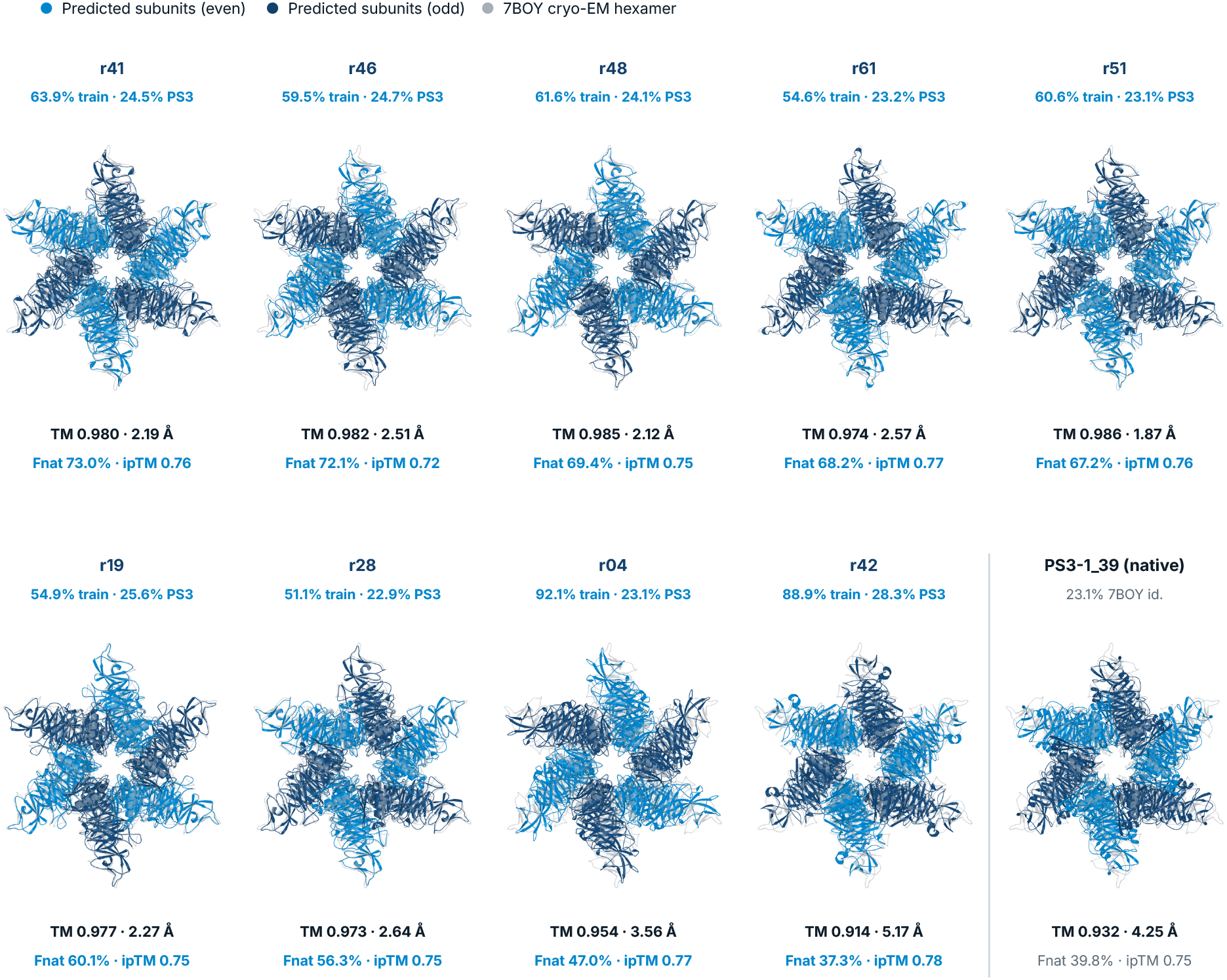
Nine AlphaFold 3 design hexamers and the natural PS3-1_39 control on one shared camera. Each panel shows the predicted six-chain assembly in alternating primary and deep blue superimposed onto the experimental 7BOY hexamer in gray, looking along the *C*_6_ axis on the shared orthographic scale of Fig. 4a. Annotations report global sequence identity to the nearest adaptation-set protein and to native PS3-1_39 (or 7BOY for the natural control), reference-normalized hexamer TM-score, whole-hexamer C*α* RMSD, 5-Å inter-chain contact recovery (*F*_nat_) and AF3 ipTM.

**Table S8:** Paired 72-draw nozzle comparison at masked PS3-1_39. Pretrained CP-Prot and the family-adapted model evaluated with identical sampling seeds. Sequence identities are global Needleman–Wunsch alignments to the nearest adaptation-set protein or to native PS3-1_39.

|  | CP-Prot | Family-adapted |
|---|---|---|
| Distinct sequences (of 72) | 71 | 72 |
| 80% identity clusters | 39 | 69 |
| Exact adaptation-set copies | 0 | 0 |
| Median adaptation-set identity (%) | 88.1 | 53.0 |
| Median native PS3-1_39 identity (%) | 23.7 | 24.1 |
| 7BOY subunit min-TM ≥ 0.8 | 55 | 50 |
| Median 7BOY subunit min-TM | 0.864 | 0.874 |
| Median 7BOY Cα RMSD (Å) | 3.42 | 3.32 |
| Native PS3-1_39 min-TM ≥ 0.5 | 65 | 66 |
| Median native min-TM | 0.865 | 0.850 |
| Median ESMFold pLDDT | 85.0 | 79.9 |

**Table S9:** AlphaFold 3 nozzle hexamers and natural-sequence controls. *F*_nat_ is the fraction of 1,353 experimental inter-chain heavy-atom contacts (≤5 Å) in 7BOY recovered after whole-hexamer US-align superposition. Designs are ordered by *F*_nat_, followed by natural PS3-1_39 and natural T7 gp12.

| Hexamer | Train<br>id. (%) | Native<br>id. (%) | Monomer<br>7BOY TM | ipTM | Hexamer<br>TM | Whole<br>RMSD (Å) | Iface<br>RMSD (Å) | *F*<sub>nat</sub><br>(%) |
|---|---|---|---|---|---|---|---|---|
| r41 | 63.9 | 24.5 | 0.913 | 0.76 | 0.980 | 2.19 | 1.73 | 73.0 |
| r46 | 59.5 | 24.7 | 0.906 | 0.72 | 0.982 | 2.51 | 2.03 | 72.1 |
| r48 | 61.6 | 24.1 | 0.914 | 0.75 | 0.985 | 2.12 | 2.43 | 69.4 |
| r61 | 54.6 | 23.2 | 0.892 | 0.77 | 0.974 | 2.57 | 2.19 | 68.2 |
| r51 | 60.6 | 23.1 | 0.921 | 0.76 | 0.986 | 1.87 | 1.75 | 67.2 |
| r19 | 54.9 | 25.6 | 0.910 | 0.75 | 0.977 | 2.27 | 2.43 | 60.1 |
| r28 | 51.1 | 22.9 | 0.923 | 0.75 | 0.973 | 2.64 | 2.68 | 56.3 |
| r04 | 92.1 | 23.1 | 0.874 | 0.77 | 0.954 | 3.56 | 2.84 | 47.0 |
| r42 | 88.9 | 28.3 | 0.858 | 0.78 | 0.914 | 5.17 | 4.33 | 37.3 |
| PS3-1_39 (native) | 100.0 | 100.0 | 0.823 | 0.75 | 0.932 | 4.25 | 3.30 | 39.8 |
| T7 gp12 (7BOY seq.) | – | 23.1 | – | 0.74 | – | 1.49 | – | – |

**Table S10:** Every family-adapted nozzle draw. All 72 draws from the step-175 checkpoint at masked PS3-1_39, reporting sequence length, ESMFold pLDDT, global identity to the nearest adaptation-set protein and to native PS3-1_39, and monomer TM-align statistics against 7BOY chain s and native PS3-1_39. Zero draws are exact copies.

| # | Draw | Len.<br>(aa) | pLDDT | Train<br>id. (%) | Native<br>id. (%) | 7BOY<br>min-TM | 7BOY<br>RMSD (Å) | Native<br>min-TM |
|---|---|---|---|---|---|---|---|---|
| 1 | r01 | 871 | 33.7 | 30.9 | 19.3 | 0.441 | 6.86 | 0.454 |
| 2 | r02 | 796 | 83.8 | 63.2 | 25.6 | 0.910 | 3.11 | 0.863 |
| 3 | r03 | 917 | 62.0 | 43.5 | 21.7 | 0.706 | 4.22 | 0.699 |
| 4 | r04 | 800 | 88.2 | 92.1 | 23.1 | 0.874 | 3.46 | 0.874 |
| 5 | r05 | 998 | 29.8 | 32.4 | 20.6 | 0.213 | 7.85 | 0.212 |
| 6 | r06 | 796 | 84.8 | 62.6 | 23.5 | 0.898 | 3.30 | 0.865 |
| 7 | r07 | 826 | 65.1 | 43.2 | 25.2 | 0.820 | 3.55 | 0.800 |
| 8 | r08 | 790 | 82.3 | 56.0 | 24.0 | 0.903 | 2.86 | 0.864 |
| 9 | r09 | 800 | 81.5 | 57.6 | 23.2 | 0.896 | 2.96 | 0.868 |
| 10 | r10 | 817 | 75.5 | 52.7 | 26.7 | 0.862 | 3.32 | 0.836 |
| 11 | r11 | 863 | 76.2 | 46.5 | 23.7 | 0.835 | 2.89 | 0.834 |
| 12 | r12 | 801 | 80.9 | 49.6 | 24.1 | 0.901 | 2.79 | 0.862 |
| 13 | r13 | 797 | 79.7 | 53.3 | 24.1 | 0.884 | 3.15 | 0.850 |
| 14 | r14 | 790 | 84.3 | 57.3 | 24.1 | 0.915 | 2.88 | 0.849 |
| 15 | r15 | 798 | 80.9 | 55.2 | 24.9 | 0.898 | 3.11 | 0.866 |
| 16 | r16 | 785 | 87.7 | 95.3 | 22.4 | 0.909 | 3.13 | 0.858 |
| 17 | r17 | 795 | 82.3 | 67.9 | 22.8 | 0.906 | 3.18 | 0.854 |
| 18 | r18 | 913 | 63.4 | 49.4 | 21.5 | 0.708 | 3.87 | 0.692 |
| 19 | r19 | 795 | 85.3 | 54.9 | 25.6 | 0.910 | 2.84 | 0.871 |
| 20 | r20 | 791 | 82.9 | 57.6 | 22.5 | 0.874 | 3.60 | 0.828 |
| 21 | r21 | 803 | 71.6 | 35.0 | 22.9 | 0.843 | 3.51 | 0.804 |
| 22 | r22 | 808 | 69.2 | 55.1 | 22.3 | 0.843 | 3.52 | 0.853 |
| 23 | r23 | 1018 | 29.1 | 25.7 | 18.3 | 0.306 | 6.39 | 0.301 |
| 24 | r24 | 856 | 26.0 | 26.0 | 20.2 | 0.294 | 7.08 | 0.294 |
| 25 | r25 | 786 | 80.0 | 61.5 | 24.1 | 0.860 | 3.88 | 0.841 |
| 26 | r26 | 792 | 80.8 | 46.2 | 25.6 | 0.891 | 3.22 | 0.863 |
| 27 | r27 | 801 | 57.7 | 34.3 | 26.6 | 0.745 | 5.18 | 0.767 |
| 28 | r28 | 792 | 81.6 | 51.1 | 22.9 | 0.923 | 2.64 | 0.863 |
| 29 | r29 | 785 | 76.8 | 33.5 | 24.7 | 0.882 | 3.23 | 0.850 |
| 30 | r30 | 853 | 68.5 | 41.8 | 24.8 | 0.703 | 3.87 | 0.705 |
| 31 | r31 | 796 | 72.8 | 48.0 | 24.5 | 0.822 | 4.51 | 0.813 |
| 32 | r32 | 782 | 75.5 | 56.3 | 24.2 | 0.874 | 3.61 | 0.853 |
| 33 | r33 | 808 | 58.9 | 32.1 | 27.1 | 0.777 | 4.57 | 0.778 |
| 34 | r34 | 825 | 87.0 | 97.2 | 24.0 | 0.879 | 3.06 | 0.877 |
| 35 | r35 | 779 | 76.2 | 46.0 | 25.5 | 0.764 | 5.00 | 0.781 |
| 36 | r36 | 829 | 79.9 | 59.9 | 24.6 | 0.857 | 2.83 | 0.857 |
| 37 | r37 | 792 | 85.3 | 64.4 | 25.0 | 0.887 | 3.70 | 0.863 |
| 38 | r38 | 790 | 86.1 | 68.6 | 23.1 | 0.908 | 3.19 | 0.854 |
| 39 | r39 | 790 | 83.2 | 53.4 | 23.5 | 0.913 | 2.94 | 0.860 |
| 40 | r40 | 791 | 83.9 | 61.4 | 24.7 | 0.915 | 2.89 | 0.859 |
| 41 | r41 | 791 | 85.4 | 63.9 | 24.5 | 0.913 | 2.92 | 0.867 |
| 42 | r42 | 786 | 83.3 | 88.9 | 28.3 | 0.858 | 3.53 | 0.878 |
| 43 | r43 | 708 | 79.6 | 46.3 | 25.2 | 0.726 | 2.82 | 0.691 |
| 44 | r44 | 802 | 85.0 | 65.8 | 24.2 | 0.899 | 2.79 | 0.871 |
| 45 | r45 | 929 | 65.1 | 43.3 | 23.7 | 0.779 | 3.32 | 0.752 |
| 46 | r46 | 802 | 81.8 | 59.5 | 24.7 | 0.906 | 3.01 | 0.875 |
| 47 | r47 | 951 | 48.9 | 31.0 | 24.5 | 0.506 | 5.16 | 0.524 |
| 48 | r48 | 797 | 86.0 | 61.6 | 24.1 | 0.914 | 2.93 | 0.858 |
| 49 | r49 | 781 | 82.2 | 48.2 | 25.5 | 0.897 | 3.19 | 0.850 |
| 50 | r50 | 61 | 41.0 | 6.6 | 2.9 | 0.051 | 4.40 | 0.051 |
| 51 | r51 | 800 | 85.1 | 60.6 | 23.1 | 0.921 | 2.65 | 0.871 |
| 52 | r52 | 864 | 51.2 | 34.9 | 24.0 | 0.654 | 5.24 | 0.684 |
| 53 | r53 | 927 | 58.7 | 49.6 | 23.0 | 0.677 | 4.47 | 0.668 |
| 54 | r54 | 776 | 80.8 | 54.6 | 24.5 | 0.902 | 2.89 | 0.848 |
| 55 | r55 | 805 | 74.8 | 37.8 | 26.4 | 0.837 | 4.03 | 0.809 |
| 56 | r56 | 789 | 73.2 | 34.7 | 26.2 | 0.863 | 3.69 | 0.855 |
| 57 | r57 | 788 | 79.5 | 70.2 | 23.5 | 0.897 | 3.24 | 0.861 |
| 58 | r58 | 785 | 87.3 | 96.7 | 22.3 | 0.912 | 3.00 | 0.859 |
| 59 | r59 | 791 | 81.4 | 56.8 | 24.9 | 0.898 | 3.40 | 0.862 |
| 60 | r60 | 786 | 79.8 | 55.3 | 25.0 | 0.890 | 3.21 | 0.858 |
| 61 | r61 | 789 | 85.7 | 54.6 | 23.2 | 0.892 | 3.39 | 0.867 |
| 62 | r62 | 804 | 83.3 | 74.2 | 24.7 | 0.855 | 3.73 | 0.832 |
| 63 | r63 | 786 | 80.1 | 52.2 | 26.7 | 0.889 | 3.24 | 0.849 |
| 64 | r64 | 876 | 42.6 | 34.9 | 22.9 | 0.548 | 5.36 | 0.554 |
| 65 | r65 | 825 | 87.7 | 97.9 | 23.9 | 0.877 | 3.06 | 0.876 |
| 66 | r66 | 781 | 77.0 | 34.6 | 28.5 | 0.883 | 3.18 | 0.854 |
| 67 | r67 | 825 | 88.0 | 97.0 | 24.2 | 0.879 | 3.08 | 0.876 |
| 68 | r68 | 851 | 59.5 | 35.7 | 21.9 | 0.683 | 3.59 | 0.679 |
| 69 | r69 | 856 | 63.2 | 34.3 | 26.3 | 0.725 | 4.22 | 0.719 |
| 70 | r70 | 852 | 63.7 | 32.2 | 27.5 | 0.774 | 3.88 | 0.819 |
| 71 | r71 | 1004 | 20.6 | 22.8 | 18.1 | 0.216 | 7.69 | 0.211 |
| 72 | r72 | 947 | 63.5 | 48.6 | 22.4 | 0.634 | 4.46 | 0.640 |

## S4 CpeT

**Table S11:** CpeT by source locus. Twelve draws per condition at each of the six loci characterized by Gasper et al. A match requires both length-normalized TM-scores against crystal chain 5HI8 A to reach 0.5. No draw from the unadapted model matches at any locus.

|  | Median crystal min-TM |  | Matches of 12 |  | Adapted |
| Source locus | CP-Prot | Adapted | CP-Prot | Adapted | median pLDDT |
|---|---|---|---|---|---|
| P-HM1 | 0.345 | 0.735 | 0 | 12 | 60.1 |
| Syn1 | 0.259 | 0.669 | 0 | 11 | 73.4 |
| Syn9 | 0.332 | 0.722 | 0 | 12 | 72.2 |
| Syn19 | 0.294 | 0.737 | 0 | 12 | 75.7 |
| S-PM2 | 0.281 | 0.669 | 0 | 12 | 64.7 |
| P-RSM4 | 0.287 | 0.774 | 0 | 12 | 81.4 |

**Table S12:** Every adapted CpeT draw. All 72 draws, ordered by decreasing pLDDT (row 38 has unrounded pLDDT 69.996, leaving 37 draws at≥70). *Best natural* is the highest min-TM against the six same-locus natural predictions. *Adaptation-set identity* is global identity to the nearest of the 155 proteins used for adaptation; no draw reproduces one exactly.

| # | Source locus | Crystal min-TM | Best natural min-TM | pLDDT | Adaptation-set identity (%) |
|---|---|---|---|---|---|
| 1 | Syn9 | 0.723 | 0.937 | 86.8 | 80.2 |
| 2 | Syn9 | 0.721 | 0.939 | 86.3 | 92.5 |
| 3 | Syn19 | 0.802 | 0.928 | 86.0 | 79.3 |
| 4 | Syn1 | 0.714 | 0.938 | 85.6 | 93.1 |
| 5 | P-RSM4 | 0.803 | 0.936 | 85.6 | 84.2 |
| 6 | P-RSM4 | 0.714 | 0.972 | 85.6 | 93.3 |
| 7 | Syn19 | 0.716 | 0.970 | 85.3 | 87.2 |
| 8 | S-PM2 | 0.708 | 0.930 | 84.9 | 88.1 |
| 9 | P-RSM4 | 0.711 | 0.925 | 84.3 | 67.2 |
| 10 | S-PM2 | 0.712 | 0.945 | 83.7 | 56.5 |
| 11 | P-RSM4 | 0.795 | 0.941 | 83.6 | 89.5 |
| 12 | P-RSM4 | 0.793 | 0.946 | 83.6 | 92.1 |
| 13 | Syn1 | 0.802 | 0.839 | 83.5 | 93.8 |
| 14 | S-PM2 | 0.714 | 0.939 | 83.3 | 78.4 |
| 15 | Syn1 | 0.803 | 0.929 | 83.2 | 74.2 |
| 16 | Syn1 | 0.798 | 0.940 | 83.1 | 92.1 |
| 17 | Syn19 | 0.799 | 0.861 | 82.9 | 61.2 |
| 18 | Syn9 | 0.799 | 0.945 | 82.9 | 82.2 |
| 19 | Syn9 | 0.783 | 0.819 | 82.9 | 95.1 |
| 20 | Syn9 | 0.796 | 0.955 | 82.6 | 71.2 |
| 21 | Syn1 | 0.713 | 0.942 | 82.4 | 72.7 |
| 22 | P-RSM4 | 0.810 | 0.919 | 81.9 | 63.4 |
| 23 | Syn19 | 0.801 | 0.930 | 81.9 | 64.9 |
| 24 | S-PM2 | 0.795 | 0.930 | 81.0 | 90.2 |
| 25 | P-RSM4 | 0.779 | 0.931 | 80.9 | 82.4 |
| 26 | Syn9 | 0.797 | 0.931 | 80.5 | 80.0 |
| 27 | P-HM1 | 0.785 | 0.858 | 79.8 | 77.0 |
| 28 | Syn19 | 0.838 | 0.900 | 79.5 | 44.1 |
| 29 | P-HM1 | 0.778 | 0.814 | 77.5 | 48.8 |
| 30 | P-HM1 | 0.769 | 0.856 | 76.9 | 66.7 |
| 31 | P-HM1 | 0.677 | 0.688 | 76.4 | 46.0 |
| 32 | P-HM1 | 0.651 | 0.694 | 76.2 | 63.7 |
| 33 | Syn1 | 0.716 | 0.879 | 76.1 | 61.9 |
| 34 | Syn19 | 0.773 | 0.891 | 76.0 | 65.4 |
| 35 | Syn19 | 0.759 | 0.898 | 75.3 | 83.6 |
| 36 | P-RSM4 | 0.812 | 0.850 | 72.8 | 44.9 |
| 37 | Syn1 | 0.603 | 0.661 | 70.8 | 38.7 |
| 38 | S-PM2 | 0.678 | 0.812 | 70.0 | 43.8 |
| 39 | P-RSM4 | 0.757 | 0.799 | 68.5 | 40.4 |
| 40 | P-RSM4 | 0.769 | 0.864 | 68.4 | 61.5 |
| 41 | S-PM2 | 0.660 | 0.737 | 68.3 | 49.7 |
| 42 | Syn9 | 0.721 | 0.767 | 63.9 | 46.0 |
| 43 | Syn9 | 0.589 | 0.696 | 61.9 | 74.2 |
| 44 | P-HM1 | 0.738 | 0.745 | 61.4 | 46.0 |
| 45 | S-PM2 | 0.685 | 0.848 | 61.1 | 39.7 |
| 46 | S-PM2 | 0.659 | 0.780 | 60.7 | 37.2 |
| 47 | S-PM2 | 0.657 | 0.799 | 60.1 | 59.5 |
| 48 | P-RSM4 | 0.656 | 0.658 | 59.8 | 31.3 |
| 49 | P-HM1 | 0.733 | 0.756 | 58.8 | 39.6 |
| 50 | P-HM1 | 0.615 | 0.632 | 58.2 | 45.3 |
| 51 | Syn1 | 0.562 | 0.658 | 58.1 | 41.0 |
| 52 | Syn19 | 0.711 | 0.731 | 57.8 | 47.2 |
| 53 | P-HM1 | 0.719 | 0.736 | 57.5 | 49.3 |
| 54 | Syn19 | 0.690 | 0.746 | 56.3 | 35.7 |
| 55 | Syn9 | 0.676 | 0.753 | 56.0 | 40.2 |
| 56 | P-HM1 | 0.762 | 0.783 | 55.7 | 43.0 |
| 57 | S-PM2 | 0.594 | 0.700 | 55.6 | 36.8 |
| 58 | Syn1 | 0.626 | 0.682 | 54.1 | 43.9 |
| 59 | P-HM1 | 0.730 | 0.763 | 53.4 | 45.0 |
| 60 | Syn1 | 0.614 | 0.649 | 53.1 | 40.5 |
| 61 | Syn9 | 0.687 | 0.708 | 49.7 | 46.7 |
| 62 | Syn9 | 0.740 | 0.775 | 49.1 | 49.7 |
| 63 | Syn19 | 0.572 | 0.604 | 48.9 | 45.2 |
| 64 | Syn9 | 0.571 | 0.666 | 47.0 | 41.0 |
| 65 | S-PM2 | 0.596 | 0.675 | 46.9 | 33.0 |
| 66 | S-PM2 | 0.579 | 0.615 | 46.3 | 31.8 |
| 67 | Syn19 | 0.517 | 0.642 | 45.9 | 38.4 |
| 68 | Syn1 | 0.501 | 0.558 | 45.6 | 41.4 |
| 69 | P-RSM4 | 0.545 | 0.569 | 44.0 | 33.7 |
| 70 | Syn1 | 0.494 | 0.549 | 43.0 | 37.8 |
| 71 | P-HM1 | 0.748 | 0.751 | 42.8 | 31.5 |
| 72 | Syn19 | 0.611 | 0.653 | 41.5 | 32.6 |

**Table S13:**
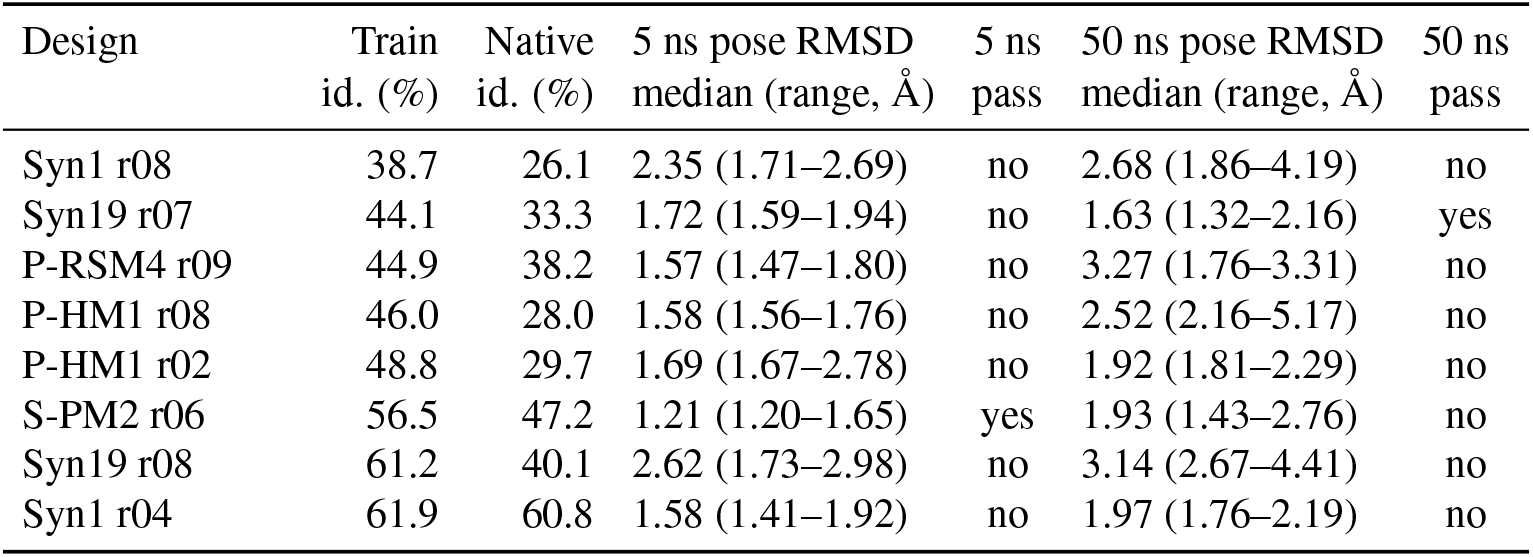
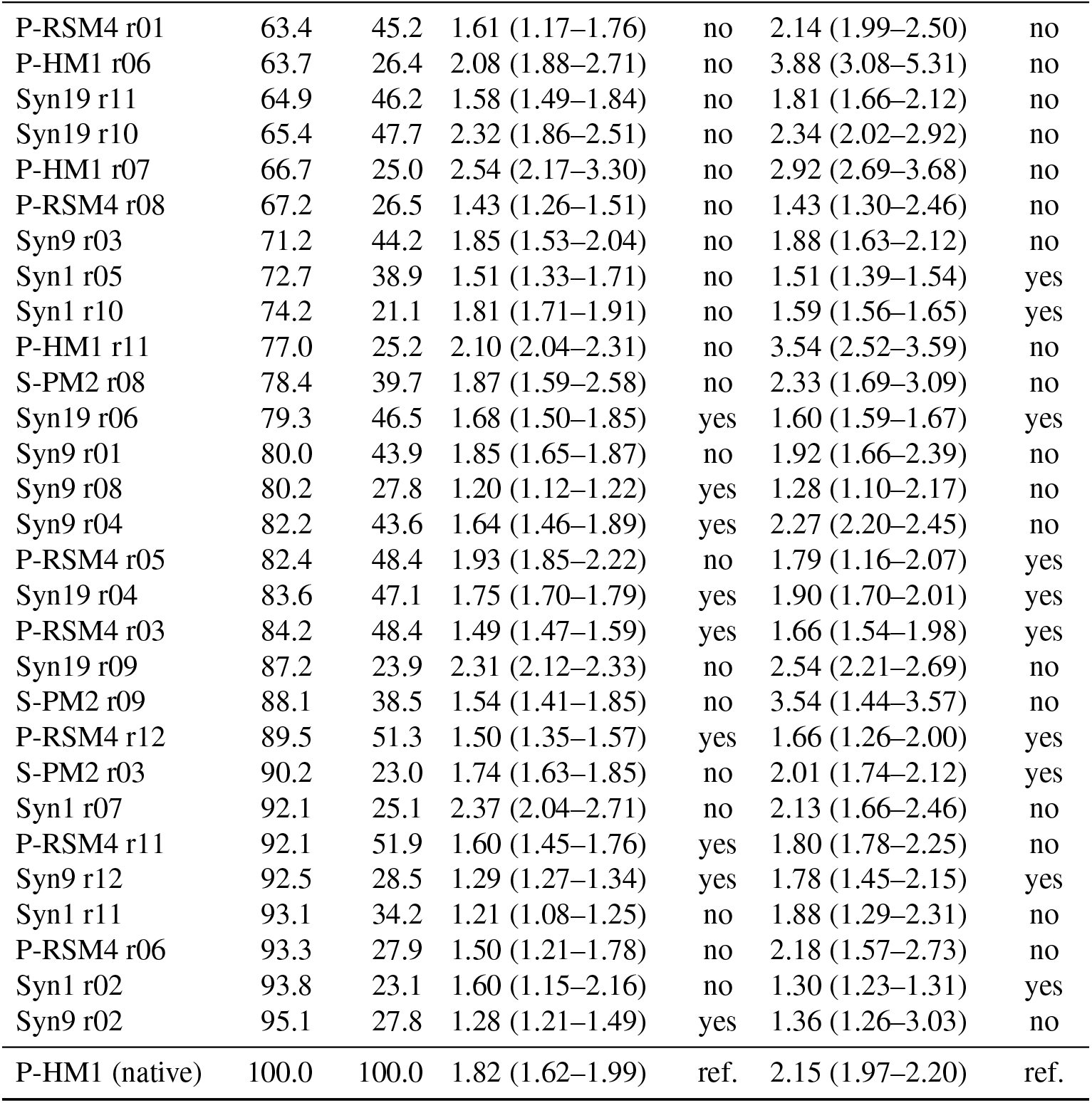
Explicit-solvent (3*Z*)-PEB dynamics across 37 confident CpeT designs and natural P-HM1. One row per design with ESMFold mean pLDDT≥70, ordered from lowest to highest adaptation-set identity, followed by the natural P-HM1 reference. For the 3×5 ns screen, pose RMSD reports the median (and min–max range) of per-replicate final-2.5-ns medians across three velocity replicates; *5 ns pass* indicates that all three replicates maintained pocket occupancy (center shift≤ 6 Å and ≥30% starting 5-Å contacts retained per frame) and intact *R/R* and *Z/Z/Z* stereochemistry across every frame, and stayed within natural P-HM1 bounds simultaneously on center shift (≤0.74 Å), pose RMSD (≤1.99 Å) and retained starting contacts (≥78.6%). For the 3×50 ns verification across three distinct Boltz-2 starting poses, pose RMSD reports the median (and min–max range) of per-trajectory final-25-ns medians; *50 ns pass* (native-like) requires pocket occupancy and intact *R/R* and *Z/Z/Z* stereochemistry across all 3,000 saved frames, all three starting poses within natural P-HM1 bounds on center shift (≤1.37 Å), pose RMSD (≤2.20 Å) and contact retention (≥74.1%), and maximum pairwise RMSD among the three final-25-ns median ligand poses≤2.17 Å (34 of 37 designs were stereochemically intact across all frames; Syn1 r04, P-RSM4 r08 and Syn19 r09 showed transient excursions only at a secondary conjugated double bond while keeping the physiological 3*Z* bond and both *R* stereocenters intact).

## S5 Notes

### S5.1 What a structural match establishes

A monomer match throughout this work means that both length-normalized TM-scores between a predicted structure and its reference reach 0.5, the conventional threshold for a shared fold. ESMFold pLDDT is reported alongside every match so that backbone agreement is evaluated jointly with prediction confidence, and oligomeric or holoprotein evaluations add AlphaFold 3 hexamer assembly, experimental contact recovery and unrestrained explicit-solvent dynamics. Direct biochemical assays of virion assembly, infectivity, chromophore binding and fluorescence are needed to test biological activity.

### S5.2 Family confusion at the integrase loci

PHROG 216 is the one family in the general panel where the requested identifier is rarely the top hit: 10 of 50 draws, against 40–47 for the other seven families. Thirty-nine of the 50 draws return PHROG 1 as their best hit, and both PHROG 1 and PHROG 216 are annotated as integrases, giving 49 of 50 correct assignments at the functional-category level (Table S3). Because the same-label retrieval control emits genuine training proteins carrying the requested label yet shows the same overlap (13 of 50 for PHROG 216 and 27 of 50 for PHROG 1), the shortfall reflects sequence-search overlap between the two integrase families.

### S5.3 Training exposure and sequence novelty in the two adapted families

The PHROG 457 nozzle adaptation set (5,858 distinct proteins across 6,079 loci, nearly all present in the pretraining corpus alongside 18 sequenced *Pseudomonas* phages) contains natural PS3-1_39 (*Pseudomonas* phage PS3-1, GenBank accession PZ627564.1) within a 61-sequence 95%-identity cluster; under the cluster-balanced schedule each of the 3,354 clusters contributes at most one locus per epoch with rotating representatives, counteracting pretraining clade redundancy to yield 72 distinct draws with zero exact copies, median adaptation-set identity 53.0% and median native-locus identity 24.1%. Likewise, the CpeT adaptation set (155 distinct proteins across 168 loci) includes five of the six natural reference sequences verbatim and the sixth (Syn19) at 97.39% identity. Both adaptations evaluate how far generated sequences can diverge from adaptation-set exemplars and crystallographic references (down to 33.5% adaptation-set identity in nozzles and 25.5–32.2% crystal identity in CpeT holoproteins) while preserving monomeric, oligomeric and ligand-pocket geometry.

### S5.4 Specialization cost outside the target family

Adapting to a single family increases mean residue negative log-likelihood on held-out general records from 2.36616 to 2.37418 for the nozzle specialist (+0.00802) and to 2.42639 for the CpeT specialist (+0.06023; Table S2). Each adapted checkpoint is therefore a family specialist, and new target families should be adapted from the pretrained CP-Prot weights.

### S5.5 Natural-sequence hexamer controls

Both natural controls were folded as six copies on AlphaFold 3 with templates disabled under the identical protocol used for the nine designs (Table S9). Natural T7 gp12 (790 aa, the sequence of 7BOY) yielded top-model ipTM 0.74, pTM 0.77, mean C*α* pLDDT 84.6 and a whole-hexamer C*α* RMSD of 1.49 Å to 7BOY (99.6% of C*α* atoms within 4 Å); its coordinate file was not archived after rigid-fit scoring, so US-align TM and 5-Å *F*_nat_ are left blank. Natural PS3-1_39 (826 aa, 23.1% global sequence identity to 7BOY) yielded top-model ipTM 0.75, pTM 0.77, mean C*α* pLDDT 83.9, reference-normalized US-align TM 0.932 (query-normalized 0.893 across 4,620 aligned residues), whole-hexamer RMSD 4.25 Å, interface C*α* RMSD 3.30 Å and 39.8% recovery (539/1,353) of 7BOY’s inter-chain heavy-atom contacts, providing a direct locus-matched baseline for the nine adapted designs.

## References

[1] Shao, B. and Yan, J. A long-context language model for deciphering and generating bacteriophage genomes. Nature Communications, 15:9392, 2024. doi: 10.1038/s41467-024-53759-4.

[2] Nguyen, E., Poli, M., Durrant, M. G., Kang, B., Katrekar, D., Li, D. B., et al. Sequence modeling and design from molecular to genome scale with Evo. Science, 386(6723):eado9336, 2024. doi: 10.1126/science.ado9336.

[3] Brixi, G. et al. Genome modelling and design across all domains of life with Evo 2. Nature, 652:1349–1361, 2026. doi: 10.1038/s41586-026-10176-5.

[4] Merchant, A. T. et al. Semantic design of functional de novo genes from a genomic language model. Nature, 649:749–758, 2026. doi: 10.1038/s41586-025-09749-7.

[5] King, S. H. et al. Generative design of bacteriophages with genome language models. Science, 2026. doi: 10.1126/science.aec2657.

[6] Chen, W., Xiao, H., Wang, X., Song, S., Han, Z., Li, X., et al. Structural changes of a bacteriophage upon DNA packaging and maturation. Protein & Cell, 11:374–379, 2020. doi: 10.1007/s13238-020-00715-9.

[7] Gasper, R. et al. Distinct features of cyanophage-encoded T-type phycobiliprotein lyase ΦCpeT: the role of auxiliary metabolic genes. Journal of Biological Chemistry, 292(8):3089–3098, 2017. doi: 10.1074/jbc.M116.769703.

[8] Madani, A. et al. Large language models generate functional protein sequences across diverse families. Nature Biotechnology, 41:1099–1106, 2023. doi: 10.1038/s41587-022-01618-2.

[9] Nijkamp, E. et al. ProGen2: Exploring the boundaries of protein language models. Cell Systems, 14(11):968–978.e3, 2023. doi: 10.1016/j.cels.2023.10.002.

[10] Lee, Y. and Yu, H. ProtFIM: Fill-in-Middle Protein Sequence Design via Protein Language Models. arXiv:2303.16452, 2023. URL https://arxiv.org/abs/2303.16452.

[11] Truong Jr., T. F. and Bepler, T. PoET: A generative model of protein families as sequences-of-sequences. In Advances in Neural Information Processing Systems, volume 36, 2023. URL https://proceedings.neurips.cc/paper_files/paper/2023/hash/f4366126eba252699b280e8f93c0ab2f-Abstract-Conference.html.

[12] Hwang, Y. et al. Genomic language model predicts protein co-regulation and function. Nature Communications, 15:2880, 2024. doi: 10.1038/s41467-024-46947-9.

[13] Dejean, T. et al. Extending protein language models to a viral genomic scale using biologically induced sparse attention. GigaScience, 15:giag081, 2026. doi: 10.1093/gigascience/giag081.

[14] Ding, H., Wu, N., and Qiu, T. CPDD: Adapting an autoregressive DNA language model for bidirectional phage genome modeling. bioRxiv, 2026. doi: 10.64898/2026.11.07.765118.

[15] Abramson, J., Adler, J., Dunger, J., Evans, R., Green, T., Pritzel, A., et al. Accurate structure prediction of biomolecular interactions with AlphaFold 3. Nature, 630:493–500, 2024. doi: 10.1038/s41586-024-07487-w.

[16] Passaro, S., Corso, G., Wohlwend, J., Reveiz, M., Thaler, S., Somnath, V. R., et al. Boltz-2: Towards Accurate and Efficient Binding Affinity Prediction. bioRxiv, 2025. doi: 10.1101/2025.06.14.659707.

[17] Eastman, P., Swails, J., Chodera, J. D., McGibbon, R. T., Zhao, Y., Beauchamp, K. A., et al. OpenMM 7: Rapid development of high performance algorithms for molecular dynamics. PLOS Computational Biology, 13:e1005659, 2017. doi: 10.1371/journal.pcbi.1005659.

[18] Eastman, P., Galvelis, R., Peláez, R. P., Abreu, C. R. A., Farr, S. E., Gallicchio, E., et al. OpenMM 8: Molecular Dynamics Simulation with Machine Learning Potentials. Journal of Physical Chemistry B, 128(1):109–116, 2024. doi: 10.1021/acs.jpcb.3c06662.

[19] Larralde, M. Pyrodigal-gv: viral gene prediction with Pyrodigal and Prodigal-gv. Software, 2024. URL https://github.com/althonos/pyrodigal-gv.

[20] Steinegger, M. and Söding, J. MMseqs2 enables sensitive protein sequence searching for the analysis of massive data sets. Nature Biotechnology, 35(11):1026–1028, 2017. doi: 10.1038/nbt.3988.

[21] Terzian, P., Olo Ndela, E., Galiez, C., Lossouarn, J., Pérez Bucio, R. E., Mom, R., et al. PHROG: families of prokaryotic virus proteins clustered using remote homology. NAR Genomics and Bioinformatics, 3(3):lqab067, 2021. doi: 10.1093/nargab/lqab067.

[22] Jordan, K., Jin, Y., Boza, V., You, J., Cesista, F., Newhouse, L., et al. Muon: An optimizer for hidden layers in neural networks. Technical report, 2024. URL https://kellerjordan.github.io/posts/muon/.

[23] Lin, Z., Akin, H., Rao, R., Hie, B., Zhu, Z., Lu, W., et al. Evolutionary-scale prediction of atomic-level protein structure with a language model. Science, 379(6637):1123–1130, 2023. doi: 10.1126/science.ade2574.

[24] Zhang, Y. and Skolnick, J. TM-align: a protein structure alignment algorithm based on the TM-score. Nucleic Acids Research, 33(7):2302–2309, 2005. doi: 10.1093/nar/gki524.

[25] Zhang, C., Shine, M., Pyle, A. M., and Zhang, Y. US-align: universal structure alignments of proteins, nucleic acids, and macromolecular complexes. Nature Methods, 19:1109–1115, 2022. doi: 10.1038/s41592-022-01585-1.

